# Miro1 Links Mitochondrial Distribution to mTORC1-MYC Signaling to Regulate Melanoma Metastasis

**DOI:** 10.64898/2026.12.16.774512

**Authors:** Gabriela L. Oliveira, Jaromir Novak, Jana Smigova, Luca Volpini, Panagiotis Botsios, Andrea Radikovská, Arash Barzegar-Yarmohammadi, Mariia Hrysiuk, Petra Brisudova, Marek Kratky, Ondrej Tolde, Zuzana Cockova, Berwini B. Endaya, Ivana Tohtova, Jan Prochazka, Michael V. Berridge, Jan Brabek, Paulo J. Oliveira, Zuzana Nahacka, Jiri Neuzil

## Abstract

Mitochondrial distribution regulates cancer cell motility; however, its contribution to tumor metastasis and metabolism remains unclear. Here, we investigated the role of mitochondrial trafficking adaptor protein Miro1 in mouse model of melanoma metastasis. Miro1 deletion impaired wound healing, invasion from 3D spheroids and reduced lung colonization in C57BL/6J mice. Miro1 loss was associated with smaller focal adhesions (FAs), impaired FA maturation, disrupted actin cytoskeleton organization, and impaired actin-FA coupling. Although mitochondrial abundance, membrane potential, and basal respiration remained unchanged, Miro1 loss altered mitochondrial morphology, reduced glycolytic ATP production, and decreased the peripheral ATP:ADP index. Furthermore, Miro1 loss increased sestrin2/AMPK activation, decreased mTORC1 signaling, reduced c-MYC-target gene and protein expression, including HK2 and LDHA, and accelerated c-MYC turnover. These changes were associated with increased p21 expression and delayed G1/S transition. Our work provides novel insights into the role of Miro1-dependent mitochondrial positioning in the metabolic regulation of metastatic progression.

**SIGNIFICANCE:** This study establishes the link between Miro1-mediated mitochondrial positioning, changes in melanoma cancer cell migration, invasion and metastasis, and metabolic changes regulating glycolytic ATP production. We reveal a novel mechanism by which Miro1 regulates cell cycle, tumor metabolism, and ATP production via AMPK activation and downregulation of mTORC1-c-MYC signaling.

## INTRODUCTION

Metastasis, the late stage of cancer progression, accounts for the majority of cancer-related deaths, since secondary tumors are often more resistant to therapeutic interventions (1). Cancer cell migration and invasion are crucial for the metastatic process, allowing tumor cells to leave the primary tumor, disseminate, and colonize distal sites (2). Cell migration is a highly energy-consuming process, particularly at the cell leading edge, where cytoskeletal remodeling, adhesion dynamics, and force generation occur (3). Mitochondria have emerged as essential metabolic and signaling hubs supporting tumor initiation, progression, and metastasis, while undergoing continuous trafficking, fusion/fission, and, under certain conditions, intercellular transfer (3–5). Experimental studies have demonstrated that during cancer cell migration and invasion, energetically competent mitochondria are preferentially recruited to the cell leading edge, close to the cortical cytoskeleton, the actin network beneath the plasma membrane (3,6). At this site, oxidative phosphorylation (OXPHOS) provides a local source of energy, facilitating signal transduction and cytoskeletal remodeling. Accordingly, OXPHOS inhibition impairs the repositioning of mitochondria towards the cortical cytoskeleton as well as their accumulation in focal adhesions (FA) (6,7). Overall, the mitochondrial network becomes polarized in the direction of cancer cell movement, resulting in spatial coupling of mitochondrial bioenergetics to cell migratory machinery (3,6,7).

Dynamic repositioning of mitochondria is mediated by motor and adaptor proteins tethering mitochondria to microtubules for long-range transport and to actin filaments that enable short-range movement of mitochondria at sites of high energetic demand (4,8). The main mitochondrial adaptor proteins, Miro1 and Miro2, are atypical mitochondrial Rho GTPases encoded by *RHOT1* and *RHOT2* genes, respectively. These type II transmembrane proteins, both embedded in the outer mitochondrial membrane, contain two GTPase domains flanking two canonical Ca^2+^-binding EF-hand motifs (4). Elevated Ca^2+^ promotes the release of Miro1/2 from motor protein complexes, arresting mitochondrial movement at sites of high metabolic demand (3,4). Miro proteins have also been implicated in the regulation of mitochondrial cristae organization, PINK1-Parkin-mediated mitophagy and mitochondria-endoplasmic reticulum contact sites (4).

Of the two Miro paralogues, Miro1 coordinates predominantly long-range microtubule transport (8), pointing to its importance in regulating the spatial distribution of mitochondria within cells. Miro1 loss is associated with reduced membrane ruffling and impaired focal adhesion formation in mouse embryonic fibroblasts (MEFs), resulting in reduced cell migration and lower peripheral ATP:ADP index (9). Miro1 expression was found to be significantly elevated in pancreatic adenocarcinoma (10), while Miro1 downregulation has been proposed to impair cell migration, tumor cell invasion, and, notably, metastatic progression of breast cancer cells (bioRxiv 2025.05.06.650999). However, the molecular mechanisms linking Miro1-dependent mitochondrial positioning to the metabolic and signaling changes that drive cancer cell migration, invasion, and metastasis remain poorly understood.

In this study, we investigated how loss of Miro1 affects migration, invasion, and metastatic dissemination of B16 melanoma cells, as well as its impact on FA maturation and actin cytoskeletal organization. We further examined how Miro1 deletion affects cellular bioenergetics and assessed the downstream consequences for metabolic and cellular signaling. Collectively, our findings support a role for Miro1 in melanoma cell motility and lung colonization, with associated changes in mitochondrial distribution, cytoskeletal organization, and cellular metabolism.

## RESULTS

### Deletion of Miro1 impairs the migratory behavior and lung colonization of B16 melanoma cells

To assess the clinical relevance of Miro1 in melanoma, skin cutaneous melanoma data from The Cancer Genome Atlas (TCGA) were analyzed by means of the Human Protein Atlas (11). High *RHOT1* mRNA expression was associated with reduced overall survival, both across the full cohort (n=98; p=0.0081; 3-year survival 59% [low] vs. 19% [high]) and, notably, when restricted to Stage III/IV patients specifically (n=34; p=0.020; 3-year survival 42% [low] vs. 0% [high]) (**Supplementary Fig. S1A)**. Whether this association reflects a direct role for Miro1 in melanoma metastatic capacity remains poorly explored. Since cell migration is a critical requirement for multiple steps of the metastatic cascade, including local invasion, intravasation, and extravasation at secondary sites (12), the role of Miro1 in this process was addressed using our previously established Miro1 knockout (Miro1^KO^) B16 melanoma cell clones (KO1-3, **Supplementary Fig. S1B**) (13). In tumors, migration often occurs collectively, with a group of cells moving in one direction while keeping the cell-cell contacts (**Fig. 1A**).

**Figure 1.**
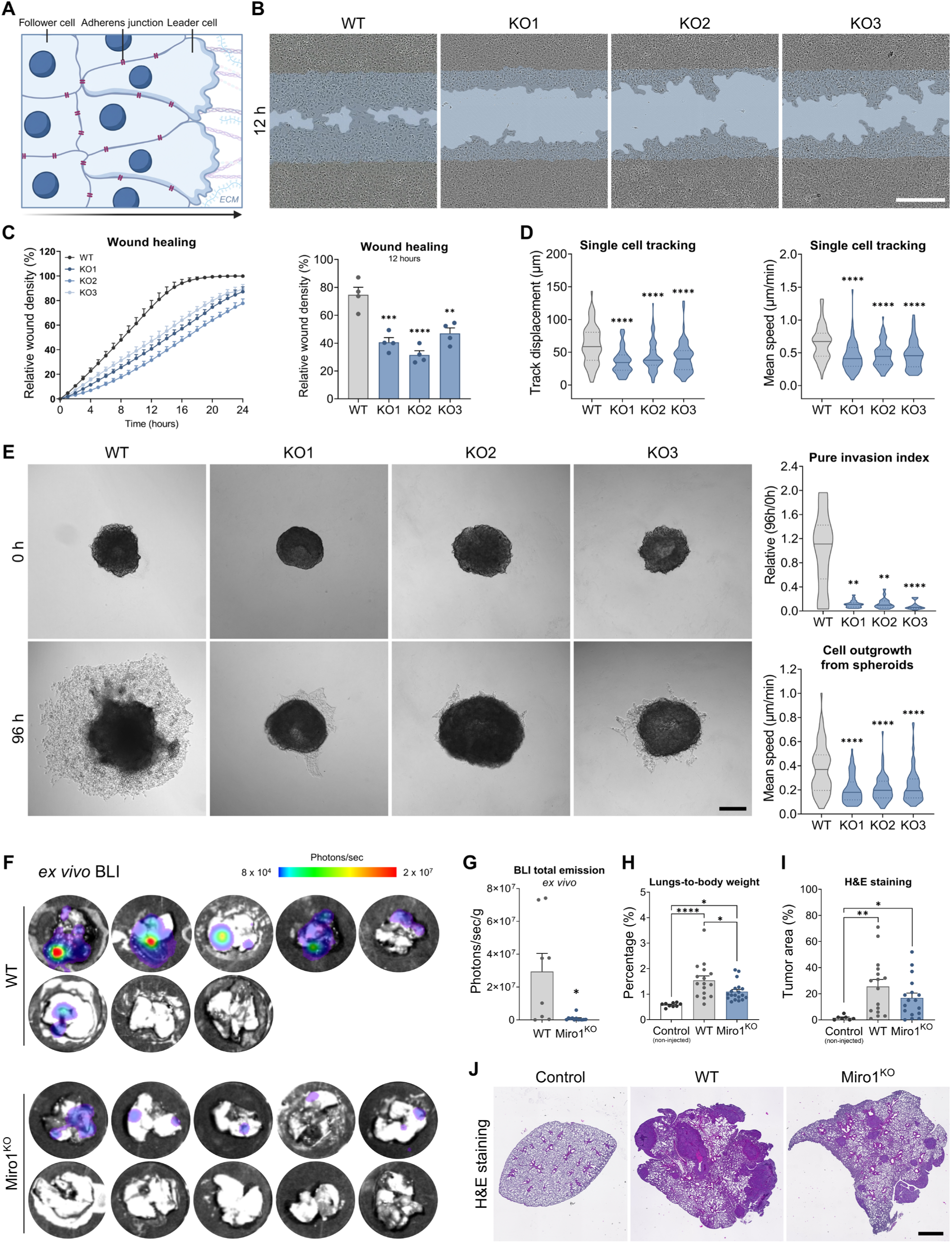
Migration, invasion and lung colonization of B16 WT and Miro1^KO^ cells. **A,** Schematic representation of collective cell migration. Cells stay connected by adherens junctions and move as a coordinated group through the extracellular matrix (ECM), with leader cells at the front and follower cells behind. The arrow indicates the direction of migration. **B,** Collective migration assessed by wound-healing assay, with representative images at 12 h. Scale bar = 400 μm. **C,** Relative wound density over 24 h (left, n=4) and at 12 h (right). **D,** Track displacement and mean speed of individual cells at the wound edge, tracked over 90 min (≥40 cells/condition, from n=3). **E**, Representative images of collagen-embedded spheroids at 0 and 96 h after embedding (scale bar = 400 μm), and the respective pure invasion index, calculated as the outgrowth area at 96 h (15–20 spheroids/condition, from n=3). The migration speed of individual cells at the periphery of the invasion area was also quantified (≥45 cells/condition, from n=3). **F**-**G,** *Ex vivo* bioluminescence imaging (BLI) at day 20, and the respective photon flux normalized to lung weight. **H,** Lung-to-body weight ratio quantification. **I,** Quantification of tumor area in H&E-stained lung sections, relative to the total lung area, and **J**, respective representative images. Scale bar = 2 mm. Data are presented as violin plots showing the median and quartiles (D and E), or as mean ± SEM (C, G-I), where each dot represents one independent experiment or mouse. Statistical analysis was performed using unpaired t-test for comparison of two means, and one-way ANOVA with Dunnett’s or Tukey’s multiple-comparison test for comparison of more than two means, as appropriate. *p<0.05, **p<0.01, ****p<0.0001.

Accordingly, collective migration was evaluated by monitoring the wound closure over time. Notably, while B16 wild-type (WT) cells closed approximately 74% of the gap at 12 h, Miro1^KO^ cells exhibited a significant delay in wound closure, indicating impaired coordinated motility (**Fig. 1B-C**). Additionally, single-cell tracking was performed to eliminate the potential confounding effect of proliferation. To this end, individual cells at the edge of a scratch wound were tracked for 90 min after the initial scratch was performed. Miro1^KO^ cells showed a significant decrease of 30-40% in both track displacement and mean migration speed compared with WT cells (**Fig. 1D**, **Supplementary Fig. S1C**). Consistent with this, doubling times were comparable between WT and KO cells, with differences in proliferation observed only at later time points (33-57 h, **Supplementary Fig. S1D**). Taken together, these findings demonstrate that Miro1 loss significantly impairs the migration of B16 cells, independently of proliferation.

To further characterize the migratory and invasive behavior of Miro1^KO^ cells, a spheroid model was employed to compare the outgrowth migration of WT and Miro1^KO^ cells. Miro1^KO^ spheroids invaded significantly less than their WT counterparts, both in terms of total outgrowth (invasion index, **Supplementary Fig. S1E**) and invasion-independent spheroid growth (pure invasion index, **Fig. 1E, Supplementary Fig. S1E**). Miro1^KO^ cells at the periphery of the invasion area also migrated more slowly, as shown by the decreased mean speed (**Fig. 1E**), consistent with the impaired single-cell motility observed in 2D assays. Miro1^KO^ cells also showed significantly decreased matrix degradation in the gelatin degradation assay compared to WT cells (**Supplementary Fig. S1F-G**), further supporting a reduced invasive capacity in the absence of Miro1.

To evaluate whether impaired migratory and invasive behavior of the Miro1^KO^ cells observed *in vitro* translates into altered metastatic colonization *in vivo*, WT and Miro1^KO^ cells expressing luciferase were injected into the tail vein of C57BL/6J mice (**Supplementary Fig. S1H)**, thereby bypassing primary tumor growth and intravasation to directly assess experimental lung colonization. At the experimental endpoint (day 20, **Supplementary Fig. S1H-I**), *ex vivo* bioluminescence (BLI) of the lungs was significantly reduced in mice injected with Miro1^KO^ cells compared to those injected with WT cells (**Fig. 1F-G**), consistent with decreased lung metastatic burden in the absence of Miro1. Consistently, the lung-to-body weight ratio was significantly reduced (**Fig. 1H**), and H&E staining showed lower mean tumor area in lungs of mice injected with Miro1^KO^ cells (**Fig. 1I-J**).

Collectively, these findings indicate that Miro1 supports efficient cell motility and invasion in two- and three-dimensional cellular models, and that its loss is accompanied by reduced metastatic colonization *in vivo*.

### Loss of Miro1 disrupts focal adhesion formation and actin cytoskeleton organization

Cell migration is a complex process involving coordinated actin polymerization, FA formation and maturation, and actomyosin-generated traction forces that drive cellular movement (**Fig. 2A**) (14). Given the impaired cell motility observed in Miro1^KO^ cells, FA and actin cytoskeleton organization were analyzed by immunofluorescence (**Fig. 2B, Supplementary Fig. S2A)**. Analysis of vinculin-stained FAs in migrating cells showed a significant decrease in vinculin signal intensity in Miro1^KO^ cells, indicating reduced vinculin association with FAs (**Fig. 2B-C**). Moreover, FAs were significantly smaller in Miro1^KO^ cells, both at the level of individual adhesions and in the total area of the cell occupied by FAs (**Fig. 2B-C, Supplementary Fig. S2A**). The spatial distribution of FAs was altered in Miro1-depleted cells, with the majority of adhesions localized at the cell periphery, close to their site of formation, rather than distributed across the cell, pointing to impaired FA maturation (**Fig. 2B, D**). In contrast, the FA shape factor and aspect ratio remained unchanged, suggesting that adhesion geometry is preserved (**Fig. 2E-F**). A similar pattern was observed when analyzing phosphorylated-paxillin (p-paxillin, Tyr118) staining, with Miro1^KO^ cells displaying reduced FA size and p-paxillin signal intensity (**Supplementary Fig. S2B-C**).

**Figure 2.**
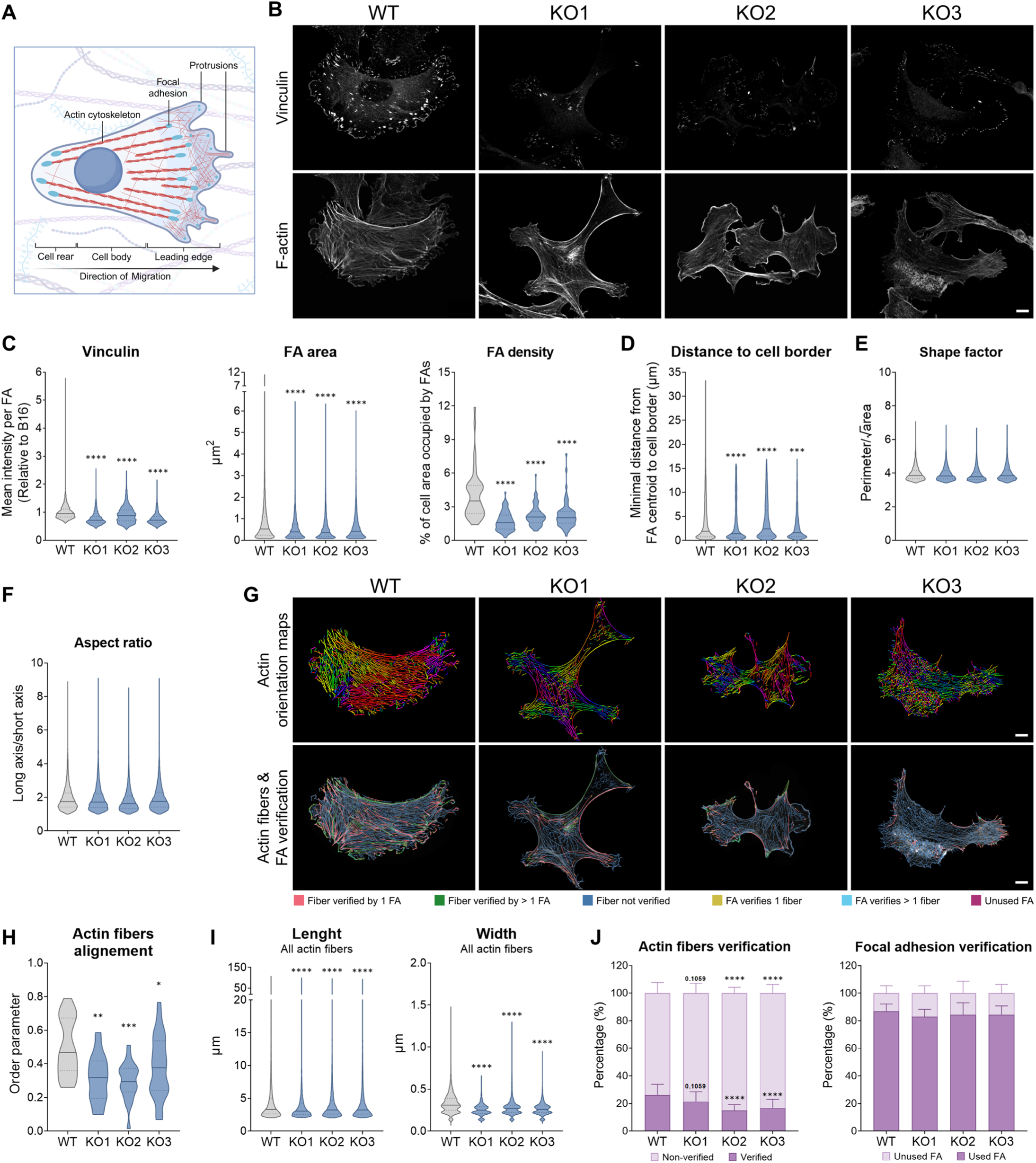
Focal adhesion and actin cytoskeleton organization in WT and Miro1^KO^ B16 cells. **A,** Schematic of the actin cytoskeleton, focal adhesions (FAs) and protrusions in a migrating cell. Cell migration begins with actin-driven protrusions of the leading edge and the formation of FAs that anchor the cell to the extracellular matrix. These adhesions then mature and generate actomyosin-dependent traction forces that pull the cell forward, while adhesions at the rear are disassembled. **B,** Representative images of WT and Miro1^KO^ cells stained for vinculin and F-actin. Scale bar = 10 µm. **C,** Quantification of vinculin intensity per FA (relative to WT), FA area, and FA density, expressed as the percentage of the cell area occupied by FAs. **D,** Minimal distance from the centroid of each FA to the cell border. **E,** FA shape factor and **F,** aspect ratio. **G,** Actin orientation maps, color-coded by fiber orientation (top), and classification of actin fibers and FAs according to their association (bottom). Fibers in contact with at least one FA were considered “verified”, and FAs in contact with at least one fiber were considered “used”. Scale bar = 10 µm. **H,** Actin fiber alignment, quantified by the order parameter (0 = fully disorganized; 1 = perfectly aligned). **I,** Length and width of individual actin fibers. **J,** Percentage of verified and non-verified actin fibers, and of used and unused FAs. Data are presented as violin plots showing the median and the interquartile range (C-F, H-I) or as mean ± SEM (J) from 45-80 cells/condition (C-F) and 15-30 cells/condition (H-J), pooled from n=4. Violin plots show the distribution of individual FAs (C-F, except FA density), cells (FA density, H) or actin fibers (I). Statistical analysis was performed using one-way ANOVA with Dunnett’s test or the Kruskal-Wallis test with Dunn’s test, as appropriate. *p < 0.05, **p < 0.01, ***p < 0.001, ****p < 0.0001.

To quantify the organization of actin, orientation maps were generated from the segmentation of actin fibers (**Fig. 2G**). Based on this segmentation, the physical association of the fibers with FAs was then determined by analyzing their spatial relationship with the segmented FAs (**Fig. 2G**). Fiber alignment was assessed using an order parameter (0 = fully disorganized, 1 = perfectly aligned), which was significantly lower in Miro1^KO^ cells compared to WT cells, indicating a more disorganized actin network with increased orientation heterogeneity (**Fig. 2G-H**). Moreover, the length and width of actin filaments were found to decrease in Miro1^KO^ cells (**Fig. 2I**). Actin fibers and FAs were classified further, based on their mutual association, with fibers in contact with at least one adhesion being considered “verified,” and adhesions in contact with at least one fiber considered “used” (**Fig. 2G**). The percentage of verified actin filaments per cell was significantly reduced in two of the Miro1^KO^ cell lines, indicating reduced spatial association with FAs (**Fig. 2J**), while the percentage of used FAs remained similar in WT and KO cells (**Fig. 2J**).

To determine whether the reduced coupling of actin fibers with FAs reflects a broader change in fiber properties, fibers were further stratified by verification status (non-verified, verified once, verified twice or more). The width of the fibers was significantly reduced across all populations in Miro1^KO^ cells, indicating that Miro1 loss leads to a general reduction in their thickness independently of their coupling with FAs (**Supplementary Fig. S2D**). This observation is consistent with decreased vinculin, which supports force transmission at FAs and, consequently, myosin II-dependent actin fiber bundling. Fiber length, by contrast, decreased primarily in non-FA-associated fibers, with FA-associated fibers largely unaffected (**Supplementary Fig. S2D**).

These findings suggest that Miro1 depletion impairs FA maturation, as reflected by smaller adhesions with less vinculin that remain at the cell periphery, and is accompanied by an overall disruption of the actin cytoskeleton organization and impaired actin-FA coupling.

### Miro1^KO^ impairs glycolysis and alters subcellular distribution of ATP:ADP index

Cell migration is a highly energy-demanding process, particularly at the leading edge of the cell. Since mitochondria are a main source of cellular ATP, the impact of Miro1 depletion on mitochondrial function and cellular bioenergetics was investigated.

Miro1 deficiency was previously shown to cause perinuclear clustering of mitochondria in B16 cells (13). To determine whether altered mitochondrial distribution is accompanied by changes in mitochondrial architecture, a comprehensive analysis of mitochondrial morphology was performed in migrating cells (**Fig. 3A, Supplementary Fig. S3A-D**). This analysis showed that total mitochondrial volume, surface area, and mass were similar between WT and Miro1^KO^ cells (**Fig. 3A, Supplementary Fig. S3B-C)**, consistent with no major change in estimated mitochondrial abundance per cell.

**Figure 3.**
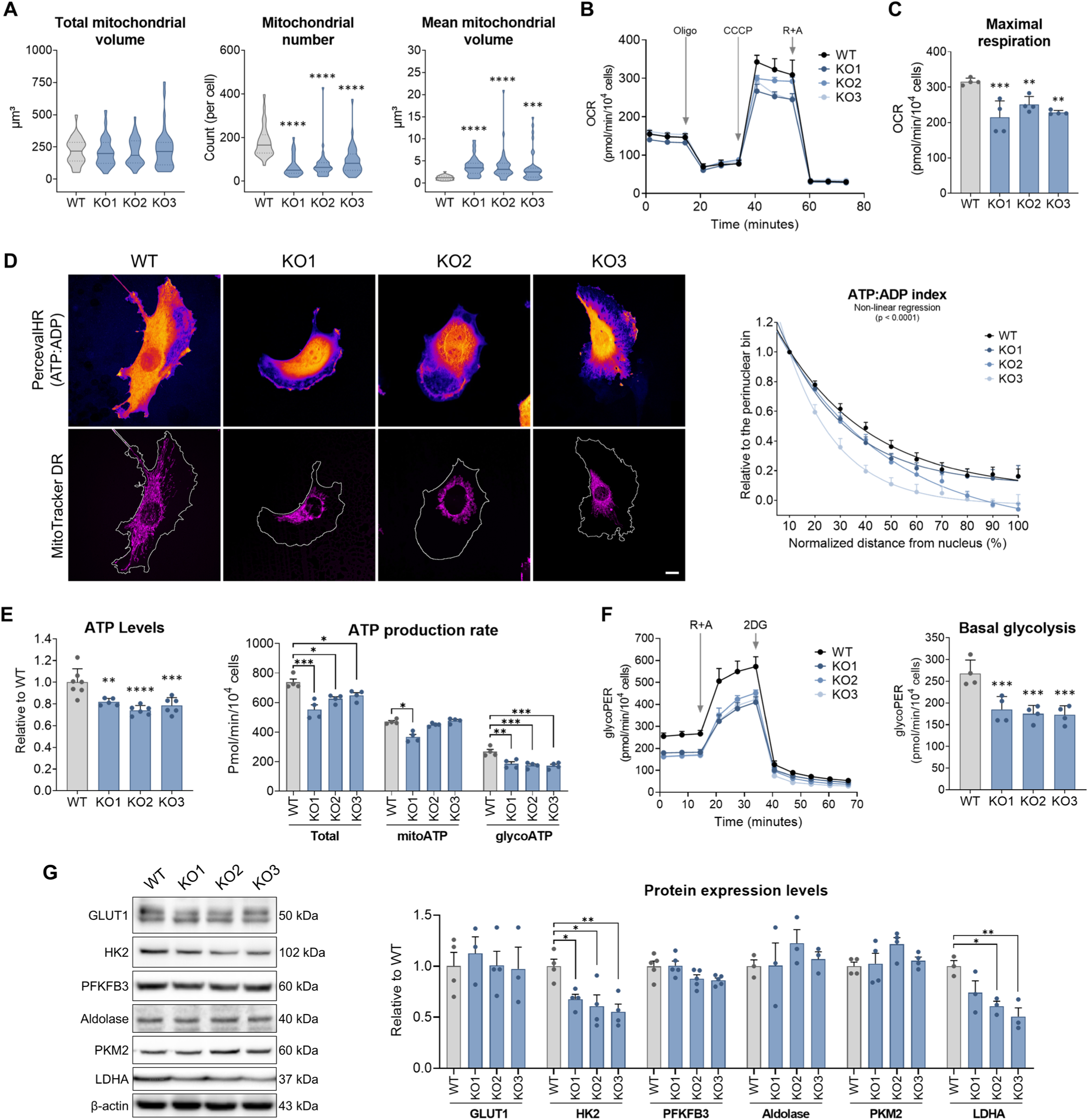
Mitochondrial architecture, bioenergetics and glycolytic rate of WT and Miro1^KO^ B16 cells. **A,** Quantification of total mitochondrial volume, number of mitochondria and mean mitochondrial volume per cell (28-41 cells/condition, from n=4). **B,** Oxygen consumption rate (OCR) kinetics after sequential addition of 1 µM oligomycin (Oligo), 2 µM CCCP, and 1 µM rotenone plus antimycin A (R+A), and the respective **C,** maximal respiration. **D,** Representative images of the relative PercevalHR fluorescence index (ATP:ADP index) and of mitochondria labeled with MitoTracker Deep Red (DR), with cell outlines shown in white. Scale bar = 10 µm. Quantification of the ATP:ADP index across ten concentric bins from the perinuclear region to the cell periphery, normalized to the perinuclear region, with the respective non-linear regression curves (∼20 cells/condition, from n=4). **E,** Total ATP levels relative to WT, and ATP production rates (total, mitochondrial [mitoATP] and glycolytic [glycoATP]). **F,** Glycolytic proton efflux rate (glycoPER) kinetics after sequential addition of 1 µM R+A and 25 mM 2-deoxyglucose (2DG), and the respective basal glycolysis. **G,** Representative western blot images and quantification of GLUT1, HK2, PFKFB3, aldolase, PKM2, and LDHA protein levels relative to WT, normalized to β-actin. Data are presented as violin plots showing the median and the interquartile range (A) or as mean ± SEM (B-G). Each dot represents one independent experiment. Statistical analysis was performed using one-way ANOVA with Dunnett’s test or the Kruskal-Wallis test with Dunn’s test, as appropriate. *p < 0.05, **p < 0.01, ***p < 0.001, ****p < 0.0001.

However, Miro1^KO^ cells showed fewer individual mitochondria per cell, with greater mean mitochondrial volume and surface area per mitochondrion (**Fig. 3A, Supplementary Fig. S3D)**. While branch number, length, and junctions per cell were unchanged, analysis of individual mitochondria revealed that these features are increased in Miro1^KO^ cells. Taken together, these results indicate fewer, larger, and more interconnected mitochondria, suggesting a shift towards a more fused network (**Supplementary Fig. S3E**). Consistently, western blot analysis of mitochondrial fusion and fission proteins showed increased mitofusin 1 (MFN1) and mitofusin 2 (MFN2) levels, and a reduced pDRP1/DRP1 ratio in two out of three of Miro1^KO^ cell lines, which resulted from increased total DRP1 levels (**Supplementary Fig. S3F**).

Mitochondrial cristae architecture was previously shown to be unaffected in B16 Miro1^KO^ cells (13). Consistent with this, mitochondrial membrane potential, basal respiration, and proton leak-dependent respiration were comparable between WT and Miro1^KO^ cells (**Fig. 3B, Supplementary Fig. S4A**), suggesting preserved basal respiratory function. However, maximal respiration and, consequently, spare respiratory capacity were decreased in Miro1^KO^ cells (**Fig. 3B-C, Supplementary Fig. S4A**), indicating a possible reduced ability to respond to elevated energetic demand. As reduced respiratory reserve can be associated with altered redox balance, reactive oxygen species (ROS) levels were also assessed. MitoSOX, MitoPY1, and CellROX fluorescence did not differ significantly between WT and Miro1^KO^ cells under basal conditions (**Supplementary Fig. S4B-D**). However, upon pre-treatment with H₂O₂, Miro1^KO^ cells showed significantly higher MitoPY1 fluorescence than WT cells (**Supplementary Fig. S4C**), suggesting that Miro1 depletion does not alter basal ROS levels, but may compromise the cellular response to this oxidative challenge.

Since efficient cell migration requires not only ATP availability but also its spatial distribution, the genetically encoded biosensor PercevalHR was used to examine subcellular gradient of the ATP:ADP index in migrating live cells (**Fig. 3D, Supplementary Fig. S4E**). In WT cells, the ATP:ADP index declined by approximately 79% from the nucleus towards the cell periphery, whereas in Miro1^KO^ cells the decline was significantly greater (**Fig. 3D**). Non-linear regression analysis of the index profiles confirmed a statistically significant steeper profile decline in Miro1^KO^ cells, suggesting a more pronounced spatial energetic deficit in the peripheral regions of the cell (**Fig. 3D**). Notably, in both WT and KO cells, the spatial gradient of the ATP:ADP index reflected the distribution of mitochondria (**Fig. 3D**).

To further evaluate the impact of Miro1 depletion on bioenergetics, total ATP levels and their production rate were assessed. Both features were significantly decreased in Miro1^KO^ cells, driven specifically by decreased glycolytic ATP production (glycoATP) while mitochondrial ATP production (mitoATP) was largely unchanged, with a modest reduction only in KO1 (**Fig. 3E**). Basal and compensatory glycolysis were also lower in Miro1^KO^ cells (**Fig. 3F, Supplementary Fig. S4F**), consistent with the observed energy deficit. To identify the molecular basis of the glycolytic defect, expression of key glycolytic enzymes and glucose transporters was assessed (**Fig. 3G**). While the protein levels of the glucose transporter 1 (GLUT1), 6-phosphofructo-2-kinase/fructose-2,6-bisphosphatase 3 (PFKFB3), aldolase, and pyruvate kinase M2 (PKM2) remained unchanged, hexokinase 2 (HK2), which catalyzes the first step of glycolysis, and lactate dehydrogenase A (LDHA) were significantly decreased in Miro1^KO^ cells (**Fig. 3G**). Immunocytochemical analysis of HK2 subcellular distribution, in which the mitochondrial region was defined by TOM20 staining and the HK2 signal was quantified inside and outside this region, confirmed the reduction in both mitochondrial and non-mitochondrial HK2 levels in Miro1^KO^ cells (**Supplementary Fig. S4G-H**).

To examine whether reduced reliance on glycolysis affects migration, cells were cultured in galactose-containing medium, which markedly reduced glycoATP and cells therefore rely mainly on oxidative phosphorylation (**Supplementary Fig. S4I**). Under these conditions, no statistically significant difference in migration was detected between WT and Miro1^KO^ cells, as assessed by track mean speed and total distance traveled (**Supplementary Fig. S4J**). Notably, B16 WT cells migrated more slowly in galactose than in glucose (**Supplementary Fig. S4J**), consistent with an effect of this metabolic adaptation on B16 cell motility, likely resulting from decreased reliance on glycolytic ATP.

Altogether, these findings indicate that Miro1 depletion impairs glycolytic capacity and alters mitochondrial morphology and the spatial distribution of the ATP:ADP index, whereas basal mitochondrial respiration is preserved.

### Miro1 depletion suppresses mTORC1 signaling and c-Myc target expression, and is associated with delayed G1/S progression

To investigate the link between Miro1 deficiency and the observed alterations in glycolysis, unbiased quantitative proteomics was performed. Gene set enrichment analysis (GSEA) using the Hallmark database revealed alterations in several important cellular processes and pathways, including cell-cycle (G2M checkpoints and E2F targets), MYC targets, and mTORC1 signaling (**Fig. 4A, Supplementary Fig. S5A**).

**Figure 4.**
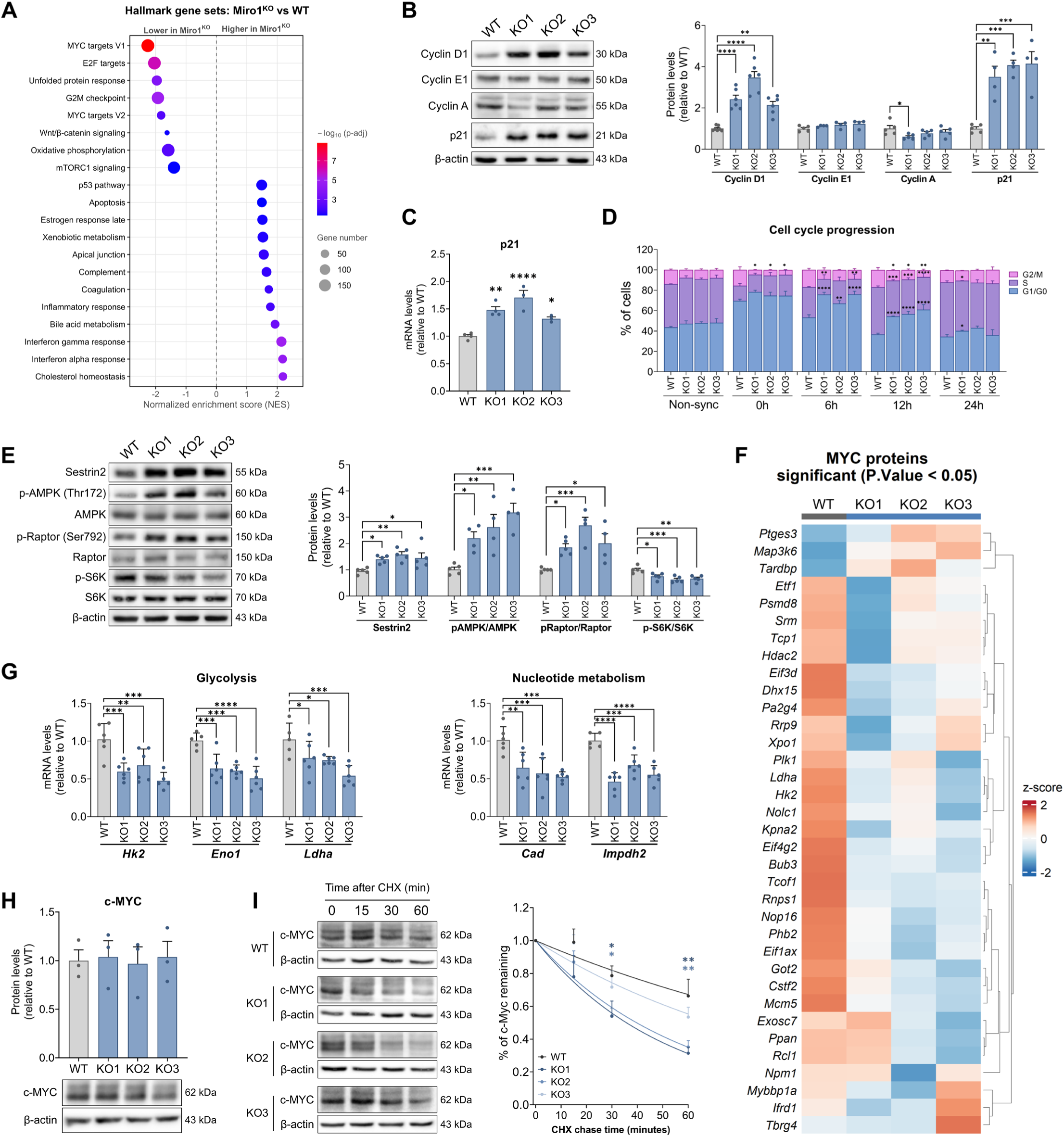
Cell cycle progression, mTORC1 signaling and c-MYC stability in B16 WT and Miro1^KO^ cells. **A,** Gene Set Enrichment Analysis (GSEA) of the proteomic data, using the Hallmark gene sets, in Miro1^KO^ versus WT cells. Dot color represents the −log10 adjusted p-value and dot size the number of genes in each set. **B,** Representative western blot images and quantification of cell cycle regulators in asynchronous cells, normalized to β-actin and relative to WT. **C**, p21 mRNA levels relative to WT. **D,** Cell cycle distribution assessed by BrdU incorporation combined with propidium iodide (PI) staining, in asynchronous cells (non-sync) and in cells synchronized by serum starvation at 0, 6, 12 and 24 h after release (n=3-6). **E,** Representative western blot images and quantification of proteins and phosphoproteins of the AMPK–mTORC1 pathway. **F,** Heat map of MYC target proteins that were differentially abundant (nominal p<0.05) in at least one Miro1^KO^ cell line compared with WT cells in the proteomic dataset, displayed as z-scores of the group means, with hierarchical clustering of the proteins. **G,** mRNA levels of MYC target genes involved in glycolysis and nucleotide metabolism, relative to WT. **H,** Representative western blot image and quantification of total c-MYC protein levels, normalized to β-actin and relative to WT. **I,** c-MYC protein stability assessed by a cycloheximide (CHX) chase, with representative western blot images and the respective decay curves. c-MYC levels were normalized to β-actin and expressed relative to time 0 (n=3-4). Data are presented as mean ± SEM (B-E, G-I), and each dot represents one independent experiment (B-E, G-H, n=3-6). Statistical analysis was performed using one-way ANOVA with Dunnett’s test or the Kruskal-Wallis test with Dunn’s test, as appropriate (B, C, E, G, H), and two-way ANOVA with Dunnett’s test (D, I). Proteomic data are from n=3-4 independent experiments per cell line and were analyzed with the fgsea algorithm with Benjamini-Hochberg adjustment (A) and limma (F). *p < 0.05, **p < 0.01, ***p < 0.001, ****p < 0.0001.

Given the GSEA differences (**Fig. 4A, Supplementary Fig. S5A-B**), the protein levels of key cell cycle regulators were assessed in asynchronous cells. Cyclin E1 was not significantly changed, whereas cyclin A was significantly reduced in KO1. Cyclin D1 was increased at protein but not at mRNA level (**Fig. 4B, Supplementary Fig. S5C**).

Importantly, the cyclin-dependent kinase inhibitor p21 was significantly increased at both protein and mRNA levels in the Miro1^KO^ cell lines (**Fig. 4B, C**). Ser15 phosphorylation of p53, a canonical upstream activator of p21 transcription, remained unchanged across the cell lines, indicating that p21 upregulation occurred without a detectable change at this p53 phosphorylation site (**Supplementary Fig. S5D**). Since p21 restrains G1/S transition, cell cycle progression was further assessed by flow cytometry using 5-bromo-2′-deoxyuridine (BrdU) incorporation combined with propidium iodide (PI) staining in synchronized cells. Following serum starvation and release, Miro1^KO^ cells showed a significant delay in G1/S progression, with reduced S-phase entry at 6 and 12 h after release compared to WT cells (**Fig. 4D**). By 24 h, the cell cycle distributions had largely converged, consistent with a kinetic delay rather than a permanent block at the G1/S transition.

Since mTORC1 signaling regulates cell growth and cell cycle progression, and GSEA of the proteomics dataset revealed alterations in this pathway (**Fig. 4A, Supplementary Fig. S5A, E**), its activity was further investigated. mTORC1 is negatively regulated by AMPK, which is activated in response to energy deficit/stress. Given the reduced ATP production and altered peripheral ATP:ADP index described above (**Fig. 3**), AMPK signaling was evaluated. Phosphorylation of AMPKα at Thr172 was significantly increased in all Miro1^KO^ clones, along with an increase in sestrin2, a stress-inducible activator of AMPK (**Fig. 4E**). This was accompanied by increased phosphorylation of Raptor at Ser792, the site by which AMPK suppresses mTORC1, and by decreased phosphorylation of the downstream target pS6K, indicating reduced mTORC1 activity (**Fig. 4E**).

Interestingly, the strongest negative enrichment in the GSEA analysis was observed for c-MYC targets (**Fig. 4A**), as reflected by the decreased abundance of several c-MYC target proteins in the Miro1^KO^ cells, including HK2 and LDHA (**Fig. 4F**). Consistently, the mRNA expression of selected c-MYC target genes, including those involved in glycolysis (*Hk2*, *Eno1* and *Ldha*), nucleotide metabolism (*Cad* and *Impdh2*), cell cycle progression (*Mcm5* and *Cdk2*), telomere maintenance (*Tert*), nuclear import (*Kpna2*), and ribosome biogenesis (*Npm1*, *Rcl1* and *Tcof1*) was decreased in all or most of the Miro1^KO^ cell lines (**Fig. 4G, Supplementary Fig. S5F-H**), suggesting reduced c-MYC transcriptional activity. Importantly, c-MYC is a short-lived protein whose levels are tightly regulated by rapid turnover (15). To further explore the basis of the observed decreased activity, c-MYC protein levels and stability were next evaluated. Total c-MYC protein levels remained unchanged in the Miro1^KO^ cell lines (**Fig. 4H**), as well as *Myc* mRNA levels (**Supplementary Fig. S5I**). However, cycloheximide (CHX) chase assay showed significantly faster c-MYC degradation in Miro1^KO^ cells compared to the WT cells (**Fig. 4I**), suggesting that Miro1 depletion affects c-MYC turnover without a consistent change in its steady-state levels.

Altogether, these findings suggest that Miro1 depletion is associated with a stress response characterized by increased sestrin2 expression and AMPK phosphorylation, reduced mTORC1 activity, and a delay in the G1/S transition. In addition, the decreased expression of c-MYC target genes and the altered c-MYC turnover point to reduced c-MYC activity as a possible contributor to the observed glycolytic deficit and the resulting energetic stress. However, the direction of causality remains to be determined.

## DISCUSSION

Miro1 plays an important role in mitochondrial distribution, and mitochondrial positioning has been implicated in the regulation of cell motility (3). It has been previously shown by us and others that Miro1 depletion results in perinuclear accumulation of mitochondria (8,13,16), but its consequences for cancer cell metabolism and signaling remain unclear. Although several studies have demonstrated the role of Miro1 in cellular migration in non-cancer models *in vitro,* its contribution to cancer cell migration and invasion *in vitro* and *in vivo* remains poorly understood (9,17). In this study, we show that loss of Miro1 impairs migration and invasion of melanoma cells *in vitro*, both in 2D and 3D models, and reduces their metastatic lung colonization in a mouse model. Intriguingly, these changes are accompanied by altered subcellular ATP:ADP index distribution and a metabolic stress response that also delays cell cycle progression.

The impairment of migration indicates that Miro1-dependent mitochondrial positioning is required for the migratory plasticity that supports cancer cell invasion and metastasis. Consistent with this idea, Miro1 deficiency impairs mitochondrial transport to the leading edge and migration in smooth muscle cells (18) and MEFs (9). It has also been suggested that Miro1 depletion impairs tumor progression in breast cancer (bioRxiv 2025.05.06.650999). In addition to Miro1, depletion of other components of mitochondrial trafficking machinery results in a similar phenotype. Both TRAK1 and TRAK2, which couple mitochondria to microtubule motors, and mediate mitochondrial positioning between perinuclear and cortical regions, affect cell migration and invasion (19,20). Similarly, immobilizing mitochondria by overexpression of a negative regulator of mitochondrial trafficking, syntaphilin (SNPH), reduces the invasive capacity of breast cancer cells (21). Interestingly, Miro2 has also been implicated in invasion and metastasis by means of a mechanism independent of mitochondrial trafficking, involving interactions with RhoA GTPase and myosin Myo9B (22).

Our findings establish a link between the altered migratory/invasive phenotype and cytoskeletal changes. The accumulation of mitochondria at the leading edge of migrating cells provides both local energy supply and a signaling platform for adhesion turnover, actomyosin remodeling, and mechanotransduction needed for cell movement (3,16,23). Perinuclear localization of mitochondria and reduction of the ATP:ADP index gradient at the cell periphery in Miro1^KO^ cells were accompanied by impaired FA maturation, including reduced FA size and abundance, and impaired actin-FA coupling. This is in line with Miro1-deficient MEFs, in which the loss of the peripheral ATP gradient was accompanied by reduced membrane ruffling, impaired FA formation, and slower migration (9).

Mitochondrial presence at the leading edge is necessary for efficient cell migration (6,7). Nevertheless, Miro1^KO^ cells exhibited no difference in mitoATP but showed decreased glycoATP production. Migration differences were no longer detectable after adaptation to galactose-containing media, implying that glycolytic ATP is required for cell migration in cells with reduced mitochondrial abundance at the leading edge.

These findings also suggest that glycolysis may contribute to FA formation and actin dynamics. In fact, glycolytic enzymes were shown to be recruited to the propagating actin waves at the cell leading edge, where local glycolytic activity drives protrusion and migration (24). Accordingly, our western blot and immunocytochemical analysis showed lower overall HK2 signal in Miro1^KO^ cells. This decrease, together with the perinuclear clustering of mitochondria, may further limit HK2 levels at the leading edge, although it was not specifically quantified here. Moreover, a recent study has identified glycolytic intermediates as regulators of Rac1-dependent actin remodeling at the sites of FA assembly (25). This is consistent with reduced actin filament organization and impaired actin-FA coupling observed in B16 Miro1^KO^ cells, which together reflects altered local energy availability and reduced glycolytic ATP and signaling at the leading edge, although direct causality remains to be established. Importantly, reduced ATP availability may further compromise myosin II-dependent contractility and actomyosin mechanotransduction (3,16,23). Consistent with this, impaired actin-FA coupling and decreased vinculin accumulation at FAs in Miro1^KO^ cells were accompanied by thinner actin fibers. FAK/Src signaling, essential for FA maturation, may also be altered by Miro1 absence, although this requires further investigation (26). Conversely, impaired FA signaling could further contribute to cytoskeletal disorganization, suggesting a potential bidirectional relationship between local cellular energy status and cytoskeletal organization.

The increased mitochondrial fusion observed in B16 Miro^KO^ cells, with no difference in total mitochondrial abundance, may reflect alterations in mitochondrial dynamics rather than changes in their content. A possible explanation is that disruption of actin filament organization in Miro1^KO^ cells could have negative regulatory effects on mitochondrial constriction during fission, favoring a more connected mitochondrial network. Alternatively, Miro1 has been reported as a negative regulator of MFN proteins, and its downregulation therefore resulted in a more fused mitochondrial network (27), consistent with our data.

One of the key findings of this study is the identification of a novel cellular adaptation to compromised mitochondrial trafficking in cancer cells. Reduced ATP production and the steeper peripheral decline in the ATP:ADP index observed in Miro1^KO^ cells most likely activate AMPK, consistent with an energetic stress response. AMPK can subsequently suppress growth-promoting mTORC1 and c-MYC signaling (28–30). mTORC1 regulates cellular growth primarily via protein synthesis at the translational level, whereas c-MYC drives cancer cell proliferation and anabolic metabolism, including glycolysis, by means of transcriptional regulation. Thus, AMPK-mediated inhibition of mTORC1 and c-MYC can halt energy-consuming processes including protein, nucleotide, and lipid synthesis during low cellular energy availability. This is consistent with altered phosphorylation of the AMPK–mTORC1 pathway components and reduced mRNA and protein levels of c-MYC targets, including HK2 and LDHA, likely responsible for the glycoATP decrease. These changes possibly contribute to the altered G1/S transition observed in synchronized B16 Miro1^KO^ cells, as indicated by increased p21 expression and reduced BrdU incorporation. The elevated cyclin D levels observed in asynchronous cells are consistent with altered G1-phase regulation and may be associated with an increased proportion of cells in G1.

The initial signal responsible for the reduced glycoATP in Miro1^KO^ cells remains unclear, neither is clear whether it is attributable to altered mitochondrial distribution or the loss of Miro1 itself. Several possible scenarios can be considered. First, c-MYC may also act upstream of AMPK. It has been shown to bind directly to promoters of multiple components of the mitochondrial trafficking machinery, including Miro1/2, TRAK2, KIF5B, and Drp1 (31). Here, *MYC* silencing impaired mitochondrial trafficking, reduced FA turnover, cell motility, and invasion, whereas c-MYC re-expression rescued the phenotype (31). Second, considering that actin cytoskeleton is not only responsible for maintaining cellular shape and structure, but also acts as a regulator of intracellular signaling, mechanotransduction and cell proliferation (32), the altered subcellular distribution of mitochondria and the resulting actin disorganization may potentially influence c-MYC signaling through several pathways. These include RhoA/ROCK and integrin-mediated FAK signaling, which regulate downstream MAPK/ERK and PI3K/AKT pathways, potentially affecting c-MYC expression, regulation, and protein stability (26,32–34). This appears consistent with our data in Miro1^KO^ cells where we observed faster c-MYC degradation. In addition, impaired FA formation may itself contribute to the reduced ATP level, since FAK inhibition has been proposed to suppress glycolysis (35). The observed disruption of FA formation in Miro1^KO^ cells therefore raises the possibility of a feedback mechanism that could affect FAK activity. All of these scenarios could ultimately contribute to decrease in ATP levels, in HK2 and LDHA expression, and in glycolytic flux. The resulting AMPK activation could in turn further suppress c-MYC signaling, establishing a feedback loop.

Genetic ablation of Miro1 in B16 cells alters mitochondrial localization without affecting basal mitochondrial function. This finding opens a perspective therapeutical window targeting the spatial distribution of mitochondria rather than mitochondrial metabolism, potentially limiting toxicity to non-cancerous tissues. Possible approaches include modulation of Miro1, inhibition of other components of mitochondrial trafficking machinery, such as TRAK1, or enhancing mitochondrial anchoring by SNPH. Miro1 modulators, represented by small molecules such as Miro1 Reducer 3, originally investigated as potential treatments for neurological diseases associated with mitochondrial damage, appear promising as a starting point for targeting mitochondrial positioning in cancer. However, their antimetastatic efficacy and safety remain to be established (36–38). Importantly, our findings link mitochondrial distribution to altered cellular signaling and metastatic behavior. Given that FAK/Src signaling controls FA dynamics, actin cytoskeletal remodeling and cell motility, further studies are needed to determine how altered mitochondrial positioning and Miro1 loss affect this pathway.

Co-targeting of Miro1 and FAK, or alternatively Src kinase, may represent a promising therapeutic approach. FAK/Src kinases are among the most investigated therapeutic targets for blocking tumor progression and metastasis in solid cancers (26). Finally, Miro1^KO^ altered glycolytic metabolism in our system, suggesting that disruption of mitochondrial trafficking may compromise the metabolic flexibility required for cancer cell invasion and metastasis. In connection with this, mitochondrial positioning has been linked to cancer cell survival and therapy resistance (20).

Our study focuses on melanoma metastasizing into the lungs and its regulation by the Miro1 protein. While in our model depletion of Miro1 has a mild effect on cell proliferation, there are cases where cell division is substantially affected (bioRxiv 2025.05.06.650999) (18). Similarly, the impact of Miro1 depletion on OXPHOS and ATP production might depend on the cell type. While no substantial changes in basal mitochondrial function were observed in our model or in MEFs (8), alterations in respiratory complex I activity and mitochondrial ATP production have been reported for vascular smooth muscle cells (18). Therefore, in future studies, we will investigate whether the role of Miro1 on metastatic tumors extends to other cancer types, i.e. whether the observed effects are of general nature.

To conclude, our findings highlight the role of Miro1-mediated mitochondrial trafficking in melanoma progression and metastatic lung colonization, suggesting a link between mitochondrial distribution, cytoskeletal organization, and metabolic regulation of cancer cells. Given the importance of metastatic dissemination as a major cause of cancer-related mortality (1) together with the association between high RHOT1 expression and reduced survival in the TCGA melanoma cohort, including stage III/IV patients, our findings support further investigation of mitochondrial positioning in metastatic disease.

## METHODS

### Materials

All materials and reagents used in this study are listed in Supplementary Table S1, together with the manufacturer and catalog number.

### Cell Culture

B16 mouse metastatic melanoma and HEK293T human embryonic kidney cells were obtained from the American Type Culture Collection (ATCC, RRID: CVCL_0159 and RRID: CVCL_0063 respectively) and cultured in high-glucose Dulbecco’s Modified Eagle Medium (DMEM) supplemented with 10% fetal bovine serum (FBS) and 1% antibiotic solution, at 37°C in a humidified atmosphere with 5% CO₂ and routinely passaged every 2-3 days upon reaching 70-90% confluence. B16 cells with Miro1 knockout (Miro1^KO^) were previously generated using CRISPR/Cas12a-mediated genome editing (13). The three independent Miro1^KO^ clones (KO1, KO2, KO3) used in this study were maintained under the same culture conditions as B16 wild-type (WT) cells.

For the galactose experiments, cells were gradually adapted to galactose by progressively replacing the glucose-containing medium with glucose-free DMEM supplemented with 10 mM galactose, 4 mM L-glutamine, 1 mM sodium pyruvate, 10% FBS, and 1% antibiotic solution (hereafter referred to as galactose medium), at 25%, 50%, and 75% (one passage each), followed by two passages in 100% galactose medium.

Cell lines expressing PercevalHR or luciferase were generated as detailed below.

All cell lines were negative for Mycoplasma, which was regularly tested using the MycoAlert Mycoplasma detection kit or by staining Vero cells (39).

### Lentiviral transduction

WT and Miro1^KO^ B16 cells expressing the cytosolic ATP:ADP biosensor PercevalHR (RRID: Addgene_163061, gift from Adam Cohen (40)) or luciferase (RRID: Addgene_104587, gift from Antonius Plagge (41)) were generated by lentiviral transduction. Plasmid DNA was amplified in the chemically competent *E. coli* strain *Stbl3* and purified using the NucleoBond Xtra Midi kit following the manufacturer’s instructions.

Lentiviral particles were produced in HEK293T cells using a standard calcium phosphate-mediated transfection protocol. HEK293T cells were seeded in 100 mm tissue culture dishes 24 h before transfection to reach 50-60% confluency at the time of transfection. Shortly before transfection, the culture medium was replaced with complete culture medium containing 25 μM chloroquine diphosphate. Master mix containing 500 μL CaCl2, the packaging plasmids psPAX2 and pMD2.G (6.7 and 3.3 μg/dish, respectively; RRID: Addgene_12260 and RRID: Addgene_12259; gift from Didier Trono), and the plasmid encoding the gene of interest was prepared (10 μg/dish). The final mixture was then added dropwise to 500 μL of 2x BBS buffer (50 mM BES, 280 mM NaCl, 1.5 mM Na₂HPO₄, pH 6.95) while gently vortexing. The mixture was incubated for 15 min at room temperature (RT) and subsequently added evenly to HEK293T cells. After 5-6 h at 37°C and 5% CO₂, the cells were washed twice with warm PBS, and fresh complete culture medium was added. HEK293T cells were further incubated for 72 h, after which the medium containing lentiviral particles was collected and centrifuged at 500 x g for 15 min at 4°C to remove cellular debris. The supernatant was then mixed with PEG-it Virus Precipitation Solution at a ratio of 1:4 (PEG-it to viral supernatant) and incubated overnight at 4°C on a roller mixer. Viral particles were pelleted by centrifugation at 1500 x g for 30 min at 4°C, resuspended in 150 μL PBS, aliquoted, and stored at -80°C in safe-lock Eppendorf tubes until use.

For transduction, WT and Miro1^KO^ B16 cells were seeded at 5 x 10^4^ cells per well in 6-well plates to reach approximately 40-50% confluency at the time of transduction.

Lentiviral particles were added together with TransDux Max according to the manufacturer’s instructions. Briefly, TransDux™ and MAX Enhancer were added to the culture medium at dilutions of 1:200 and 1:5 (v/v), respectively, and target cells were then transduced with viruses at a multiplicity of infection (MOI) of 5–10. Cells were incubated at 37°C for approximately 48-72 h, after which they were washed twice with warm PBS and allowed to recover in fresh culture medium.

Cells expressing PercevalHR were selected by fluorescence-activated cell sorting (FACS) based on FITC fluorescence using a BD FACSAria Fusion cell sorter (RRID:SCR_025715). Expression of PercevalHR and Luciferase in WT and Miro1^KO^ B16 cells was confirmed by fluorescence microscopy and bioluminescence imaging, respectively.

### Cell proliferation

Cells were seeded at 2 x 10^3^ cells/well in a 96-well plate, with 10-12 technical replicates per condition and allowed to adhere for 3 h. Following attachment, the plate was transferred to the Incucyte S3 microscope (Sartorius, RRID: SCR_023147) and kept at 37°C in a humidified atmosphere with 5% CO₂. Phase-contrast images were acquired every 3 h for 5 days. Cell proliferation was quantified by measuring the occupied area (percentage of confluency) over time using the Incucyte Base Software Module from 4 independent experiments.

### Single-cell tracking

Cells were seeded on fibronectin-coated 12-well plates, allowed to adhere and proliferate until reaching full confluency. A scratch was then formed in each well using a sterile 200 μL pipette tip. Detached cells were removed by washing with warm PBS, and fresh culture medium was added. Time-lapse images were acquired every 30 min for a total of 90 min, using the Leica Thunder system with the LAS-X Navigator software module. Manual single-cell tracking using the TrackMate plugin in Fiji was applied to approximately 40 cells per condition from 3 independent experiments.

### Wound healing assay

Cells were seeded at 2.5 x 10^4^ cells/well in the Incucyte Imagelock^TM^ 96 multi-well plate, with at least 12 technical replicates per condition, and incubated for 24 h at 37°C in a humidified atmosphere with 5% CO₂. A uniform scratch was made in each well using the Incucyte 96-Well Woundmaker Tool, and cells were washed twice with fresh culture medium to remove floating cells. Subsequently, the plate was transferred to an Incucyte S3 microscope, and images were acquired every hour for 24 h. Relative wound density was determined using Incucyte Scratch Wound Analysis Software Module, from 4 independent experiments.

### Spheroid assay

Spheroids were prepared in 2% agarose mold solidified in MicroTissues® 3D Petri Dish® micromolds, as previously described (42). Each mold was filled with a suspension of 2 x 10^5^ cells and allowed to settle for 15 min before centrifugation at 180 x g for 10 min. Spheroids formed over 72 h were subsequently embedded in rat tail collagen (1 mg/ml) (42). To monitor invasion over time, images were acquired at the starting point of the experiment (0 h) and at 96 h using the Leica Thunder system equipped with the LAS-X Navigator software module. The spheroid area was then delineated in Fiji, either by thresholding or by freehand selection. The invasion index was calculated as the normalized ratio of the spheroid area of interest to the starting spheroid area (0 h). To distinguish outgrowth from expansion of the central spheroid, the area occupied by invading cells excluding the central spheroid (pure invasion index) was also calculated. Manual tracking of individual invading cells was performed using the TrackMate plugin in Fiji, in approximately 45 cells per condition, from 3 independent experiments.

### Gelatin degradation assay

The QCM^TM^ Gelatin Invadopodia Assay (Red) was performed according to the manufacturer’s instructions. Cells were seeded on the fluorescent gelatin matrix and incubated for 48 h. Fluorescence and brightfield images were acquired using the Leica Thunder microscope. Image analysis was performed in Fiji from 3 independent experiments, where the gelatin channel was segmented by thresholding and masking to obtain the degraded area. The cell area was outlined manually on the brightfield images. The degraded area was normalized to the corresponding cell area.

### Animal model and metastasis monitoring

For *in vivo* experiments, male C57BL/6J (RRID: IMSR_JAX:000664) mice 12-15 weeks of age were randomly assigned to experimental groups. All animal care and experimental protocols were designed and conducted in accordance with the guidelines of the Animal Care Committee of the Czech Academy of Sciences and the Ministry of Health of the Czech Republic, in agreement with the Animal Protection Law of the Czech Republic (license number AV CR 3514/2025 PPZ). Mice were housed under standard conditions, with a 12-h light/dark cycle and provided *ad libitum* access to food and water.

C57BL/6 mice were intravenously (i.v.) injected via the tail vein with B16 WT or B16 Miro1^KO^ cells expressing luciferase at 0.5 x 10^6^ in 100 μL PBS. The animals were monitored regularly during the experiment. At the endpoint (day 20), animals received an intraperitoneal (i.p.) injection of D-luciferin (15 mg/ml, 100 µL per 10 g of animal body weight) and were placed under isoflurane anesthesia (2-3%) after 10-20 min.

Mice were then sacrificed by cervical dislocation, and lungs were excised for bioluminescence imaging (BLI) using the LagoX system (Spectral Instruments Imaging, RRID:SCR_026303). To quantify emitted light, regions of interest (ROI) were drawn, and photon flux (photons/second) was determined using the Aura software (Spectral Instruments Imaging, RRID:SCR_023405). All ROIs were corrected for the background ROI, and emission was normalized to lung weight. The lung-to-body weight ratio was calculated and expressed as percentage.

### Hematoxylin and eosin (H&E) staining

To further analyze the tumor burden, lungs were fixed overnight in 4% PFA. After two washes with PBS, the samples were incubated for 30 min in 0.1 M glycine. The caudal lobe of the lungs was then transferred to 70% ethanol, followed by paraffin embedding. From formalin-fixed paraffin-embedded tissue blocks, sections of 2 μm were cut using a rotary microtome (Leica Biosystems RM2255, RRID:SCR_020229) and mounted on standard glass slides. Sections were automatically stained with hematoxylin and eosin (H&E), using a multistainer slide stainer (Leica Biosystems ST5020, RRID:SCR_025021) and subsequently mounted using an automated glass coverslipper (Leica Biosystems CV5030, RRID:SCR_020212).

H&E-stained lung sections were imaged in a two-step process consisting of whole-slide overview imaging followed by manual delineation of regions of interest (ROIs) corresponding to entire individual sections. Imaging was performed using a Cytation 5 imaging system (RRID:SCR_019732) equipped with a 4x objective (NA 0.13).

Individual ROIs were stitched in Gen5 Image+ software (iBioTech; v3.11.19), and RGB overlays were generated using Fiji software and subsequently analyzed with a custom deep learning (DL) model for segmentation of tumor metastases, as follows. The DL model was trained in arivis Cloud (Carl Zeiss Microscopy) using ten randomly selected images in which regions of healthy tissue, tumor tissue, and background were manually annotated. The trained DL model was then exported and applied to the entire dataset using arivis Pro (Carl Zeiss Microscopy; v4.5.0) software. Tumor burden was quantified as the percentage of the total section area occupied by tumor tissue.

### Immunocytochemistry

Cells were seeded on glass coverslips coated with 1.5 μg/cm^2^ fibronectin, placed in a 6-well plate, at 5 x 10^4^ cells/well. After 24 h, the samples were fixed with warm 4 % paraformaldehyde in PBS for 10 min, and permeabilized with 0.05% Triton X-100 and 0.1 M glycine in PBS for 5 min. Following 3 washes with PBS, the cells were blocked with 10% BSA in PBS for 30 min and stained overnight at 4°C with the respective primary antibodies (**Supplementary Table S2**) diluted in the staining solution (1.5% BSA, 0.05% Saponin, and 0.01 M glycine in PBS). Samples were then washed five times with 0.05% saponin in PBS and incubated for 2 h at RT with the respective secondary antibody (**Supplementary Table S2**), protected from light. Cells were then washed twice with PBS, counterstained with 1 μg/mL Hoechst 33342 for 10 min, washed once with distilled water, air-dried, and mounted using the Vectashield Vibrance antifade mounting medium.

Images were acquired using the Nikon Eclipse Ti2 confocal laser scanning microscope (RRID:SCR_021068) equipped with the Yokogawa CSU-W1 spinning disk module with a z-step size of 0.3 μm, using a 100x objective. Acquisition settings were kept constant during experiments.

### Actin cytoskeleton and focal adhesion analysis

Vinculin and actin staining images were used to analyze the characteristics of focal adhesions and stress fibers, respectively, and their functional coupling. p-paxillin staining was used as an additional marker of FAs. Cells were seeded as described in the previous section and labeled with SiR-actin (1:1,000) and verapamil (1:100) for 1 h before fixation, following the manufacturer’s instructions. After washing with PBS, cells were fixed, and the immunocytochemistry protocol described above was followed. Z-stacks were acquired for each channel, and SUM projections were generated using Fiji. Images were analyzed using two complementary approaches: the Python-based script for Fiji “FA Analyzer” (43) was used to was used to quantify FA morphology, spatial distribution and intensity, and the Focal Adhesion and Filament Cross-Correlation Kit (FAFCK) (44) to quantify actin fiber properties (length, width and alignment, expressed as the order parameter) and the association between FAs and actin fibers.

FA analyzer workflow requires 8-bit images of focal adhesions and a binary cell mask defining the cell borders. In order to generate the cell mask, the actin channel was used to delineate individual cells. Actin images were subjected to background subtraction, followed by Gaussian blurring and median filtering. Cell outlines were then obtained using Otsu thresholding, and user input was applied to ensure that only individual cells were selected for analysis. For p-paxillin samples, cell masks were generated from brightfield images using napari (RRID:SCR_022765). In both cases, the resulting binary cell masks were then used by the script to define the cell boundaries and quantify the FA area and frequency, aspect ratio, shape factor, and distance from the FA centroid to the cell border on a per-cell basis (43). Additionally, the FA masks generated by the script were used to calculate the intensity of vinculin and p-paxillin from the original non-processed SUM projections of the respective channels. Analysis was performed in 45-80 cells per condition from 4 independent experiments, and p-paxillin staining in 15-30 cells per condition.

The FAFCK software is an open-source tool based on Java that enables automatic segmentation and correlation of FAs and actin fibers (44). Before analysis, vinculin SUM projection images were subjected to background subtraction, followed by contrast enhancement using CLAHE and by Gaussian blurring to improve signal-to-noise ratio. Following pre-processing, vinculin and actin images were loaded into the FAFCK software and automatically thresholded and segmented. User input was applied when necessary, particularly to refine the detection and subsequent segmentation of FAs.

Orientation maps for the actin channel were generated automatically following fiber segmentation. The association and verification of actin fibers and focal adhesions were performed automatically by the software based on the respective segmentation outputs and spatial correlation. Analysis was performed in 15-30 cells per condition from 4 independent experiments.

FA and actin fiber parameters were analyzed per individual FA or fiber, and cell-level parameters (such as FA density, actin order parameter, and fraction of verified fibers and used FAs) per cell.

### Hexokinase 2 quantification

For quantification of the signal of hexokinase 2 (HK2), the SUM projections were used. The analysis was done on a per-cell basis, using the Raw Integrated Density (RawIntDen) measured in Fiji, and normalized to the total cell area for all regions. Segmentation of mitochondria was done based on the TOM20 channel by Otsu thresholding of the SUM projection, after background subtraction, Gaussian blurring and median filtering. Cell delineation was performed using brightfield images with napari. The HK2 signal was quantified within the mitochondrial region, non-mitochondrial region (total cell area excluding mitochondria), and the total cell area, from 35–59 cells per condition.

### Mitochondrial morphology analysis

For the assessment of mitochondrial morphology and localization in migrating cells, a wound healing assay was performed using the ibidi Culture-Insert 2-Well. To this end, the inserts were placed in 35 mm glass-bottom Petri dishes, and cells were seeded into each insert well at a density of 1.75 x 10^4^ cells/well. After 24 h, the insert was removed to create a well-defined wound, fresh growth medium was added, and the cells were imaged 6-8 h later. Mitotracker^TM^ Deep Red (100 nM) and Cell Mask Orange (1:1,000) were added to the cells 45 min before imaging. After 2 washes with the growth medium, the cells were imaged using the Nikon Eclipse Ti2 microscope equipped with the Yokogawa CSU-W1 spinning disk module set at fluorescence excitation using 561 nm and 640 nm lasers, with a z-step of 0.3 μm, using a stage-top incubator (37°C, 5% CO₂). The acquired images were deconvolved using Huygens Professional software (v16.10) prior to analysis. Mitochondria 3D analysis was performed using the Fiji plugin “Mitochondria Analyzer” (v2.3.1) (45), using the default settings, block size of 1.45, and C value of 9. Mitochondrial morphology parameters were calculated per cell or per individual mitochondrion, as indicated in the respective graphs. The analysis included 28-41 cells per condition from 4 independent experiments.

#### PercevalHR imaging assay

The subcellular distribution of the ATP:ADP index was quantified using the genetically encoded ratiometric sensor PercevalHR, which has excitation peaks at ∼440 nm in ADP-bound and ∼490 nm in ATP-bound state. Cell lines expressing PercevalHR were seeded in 35 mm glass-bottom dishes coated with 1.5 μg/cm^2^ fibronectin at 5 x 10^4^ cells/well. On the following day, cells were labeled with 100 nM MitoTracker Deep Red for 30 min at 37°C to visually relate mitochondrial position to the PercevalHR signal and washed twice with fresh culture medium. Cells were imaged using the Nikon Eclipse Ti2 confocal laser scanning microscope equipped with a Yokogawa CSU-W1 spinning disk module, Plan Apo VC 60x WI objective (NA 1.2), and stage-top incubator (37 °C, 5% CO₂). Images were acquired in bottom-top direction to minimize photobleaching of sensor at the leading edge, at 0.11 x 0.11 μm pixel size and 0.3 μm z-step, using sequential excitation with 445 and 488 nm lasers and detection with a 525/25 emission filter. An acute treatment with oligomycin (1 μM) and 2-deoxyglucose (2DG, 25 mM) was performed to verify the probe responsiveness to ATP depletion (Supplementary Fig. S4E).

The acquired images were z-projected using the SUM function, and a normalized difference image was calculated using Fiji according to the following formula, where ChannelATP and ChannelADP denote the 488 and 445 nm excitation channels, respectively:

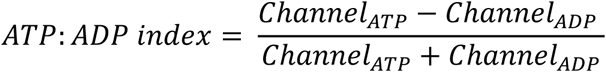

This formula defines a relative index (hereafter referred to as ATP:ADP index), where the normalization to the sum of both channels reduces the dependence on the overall probe concentration. To quantify the spatial distribution of the ATP:ADP index across the cell, the nucleus and cell outline of each cell were segmented using Cellpose 3 (RRID: SCR_021716) with fine-tuned cyto3 models, optimized for each compartment. Based on the obtained masks, a geodesic distance map from the nuclear boundary to the cell periphery was computed within the cell mask to account for cell shape and divided into 10 deciles of normalized distance. The mean ATP:ADP index was then quantified for each bin and expressed relative to the first bin adjacent to the nucleus, set to 1. The analysis pipeline was developed as a custom script written by the Imaging Methods Core Facility (IMCF) at BIOCEV. The ATP:ADP index was analyzed in approximately 20 cells per condition from 4 independent experiments

#### Intracellular ATP levels

Intracellular ATP levels were determined using the CellTiter-Glo® Luminescent Cell Viability Assay according to the manufacturer’s instructions. Cells were seeded in white opaque 96-well plates at 10^4^ cells/well with at least 3 technical replicates per condition and allowed to adhere overnight. On the day of the experiment, the plates were equilibrated at RT for 30 min before addition of the CellTiter-Glo® reagent to each well in a 1:1 ratio with the culture medium. Plates were shaken on an orbital shaker for 2 min to induce cell lysis, protected from light, and incubated at RT for 10 min to allow luminescent signal stabilization. The signal was recorded using the Tecan Infinite 200 PRO plate reader (RRID:SCR_020543), and ATP values were normalized to cell mass assessed in a parallel plate by crystal violet staining. Briefly, cells were washed with PBS, fixed with 4% paraformaldehyde for 15 min at RT, and washed thrice with PBS for 5 min under gentle shaking. Cells were then stained with 50 μL of 0.05% crystal violet solution for 1 h at RT. Excess dye was removed, and cells were washed thrice with PBS. Crystal violet was solubilized by adding 100 μL of 1% SDS per well and incubating for 30 min under high-speed agitation. Absorbance was assessed at 595 nm using the Tecan Infinite 200 PRO plate reader, from 5-7 independent experiments.

#### Oxygen consumption and acidification rates

Oxygen consumption rate (OCR) and the extracellular acidification rate (ECAR) were assessed using the Seahorse XFe96 Extracellular Flux Analyzer (Agilent, RRID: SCR_019545). The cells were seeded in Seahorse XF96 cell culture microplates previously coated with poly-L-lysine at 10^4^ cells/well, with 6-12 technical replicates per condition, 24 h before the experiment. XFe96 sensor cartridges were placed in a 96-well calibration plate containing 200 μL/well calibration buffer and left to hydrate overnight at 37°C.

For the Mito Stress protocol, cells were washed thrice with warm serum-free DMEM (D5030) supplemented with 25 mM glucose, 4 mM L-glutamine, 1 mM sodium pyruvate, and 5 mM HEPES, pH 7.4 (hereafter referred to as the Seahorse medium).

The cells were then incubated in the Seahorse medium at 37 °C in a non-CO₂ incubator for 1 h. OCR measurements were obtained in different respiratory states by sequential injection of A) 1 μM oligomycin, B) 2 μM CCCP, and C) 1 μM rotenone and 1 μM antimycin A.

For the glycolytic rate and ATP production rate evaluation, cells were washed twice with warm Seahorse medium, incubated at 37 °C in a non-CO₂ incubator for 1 h, with the last wash right before placing the plate in the instrument. For the ATP production rate assay in cells growing in media with galactose, glucose in the Seahorse medium was replaced with 10 mM galactose. OCR and ECAR were evaluated after sequential addition of A) 1 μM rotenone + 1 μM antimycin A, and B) 25 mM 2DG for glycolytic rate; and A) 1 μM oligomycin, and B) 1 μM rotenone and 1 μM antimycin A for ATP production rate.

After loading the compounds into the respective ports, the sensor cartridge and calibration plate were inserted into the XFe96 Extracellular Flux Analyzer for calibration. Following calibration, the experimental plate was inserted, and OCR and ECAR data were acquired using 3-min mixing and 5-min evaluation cycles. For normalization purposes, cells were labeled with 5 μg/mL of Hoechst 33342, and the number of nuclei per well was counted using the Cytation 5 Cell Imaging Multi-Mode Reader at the end of the experiment.

The respiratory parameters, proton efflux rate (PER), glycolytic PER (glycoPER), and ATP production rates were calculated from the OCR values and ECAR data using the Wave software (Agilent, RRID:SCR_014526), according to the manufacturer’s instructions. ECAR was converted into PER using the buffer capacity of the assay medium (2.5 mmol/L/pH), determined with the Agilent buffer factor macro, and the acidification caused by CO₂ released from mitochondrial respiration was subtracted to obtain the glycoPER. The mitochondrial ATP production rate (mitoATP) was calculated from the oligomycin-sensitive OCR using the manufacturer’s default P/O ratio (2.75), and the glycolytic ATP production rate (glycoATP) from the glycoPER values. Total ATP production was calculated as the sum of mitoATP and glycoATP. All parameters were normalized to the number of nuclei per well.

#### Live-Cell Flow Cytometry

Live-cell flow cytometry was used to assess several mitochondrial and metabolic properties in B16 cells (see below). For all experiments, unless stated otherwise, B16 cells were seeded 1 day prior to the experiment at 1.5 x 10^5^ cells/well in a 6-well plate and harvested by trypsinization. To exclude dead cells from the analysis, 1 μg/mL Hoechst 33258 was added immediately before the assay, and the samples were kept on ice. Fluorescence was recorded with the BD LSRFortessa^TM^ SORP (RRID: SCR_018655), and Hoechst 33258 fluorescence was detected using the Pacific Blue channel (405 nm laser, 450/50 nm bandpass filter). Forward scatter (FSC) and side scatter (SSC) were used to exclude debris, followed by singlet discrimination using forward scatter area versus forward scatter height (FSC-A/FSC-H) gating. Data analysis was performed using FlowJo software (v10, RRID: SCR_008520).

Fluorescence intensity was quantified as the median fluorescence intensity of the singlet, live-cell population, from 3-6 independent experiments.

### Mitochondrial mass evaluation

To quantify mitochondrial content in B16 cells, mitochondrial mass was evaluated using the fluorescent MitoTracker Deep Red. After harvesting, cells were resuspended at 10^6^ cells/mL in complete culture medium containing 50 nM MitoTracker Deep Red and incubated for 30 min at 37°C, protected from light. Following incubation, cells were washed twice and resuspended in PBS. Fluorescence of MitoTracker Deep Red was detected on the APC channel (640 nm laser, 670/14 nm bandpass filter).

### Mitochondrial membrane potential evaluation

Mitochondrial membrane potential (ΔΨ) was assessed using tetramethylrhodamine methyl ester (TMRM). After harvesting, cells were resuspended at 10^6^ cells/mL in PBS. TMRM was added at the final concentration of 50 nM, and cells were incubated for 30 min at 37°C, 5% CO₂. As a positive control for membrane depolarization, CCCP was added 5 min prior to TMRM staining at the final concentration of 0.5 μM. Fluorescence of TMRM was detected using the PE-A channel (561 nm laser, 586/15 nm bandpass filter).

### Mitochondrial superoxide anion detection

Mitochondrial superoxide anion was assessed using the MitoSOX probe, as previously described (46). Briefly, after harvesting, cells were washed in PBS containing Mg^2+^ and Ca^2+^ (CPBS) and resuspended at 10^6^ cells/mL in CPBS. MitoSOX was added at the final concentration of 1 μM, and cells incubated for 30 min at 37°C, protected from light, in a shaking heating block. Antimycin A (5 μM), used as a positive control, was added to control samples 5 min before the staining. Following incubation, cells were washed thrice and resuspended in CPBS. MitoSOX fluorescence was detected using the Qdot605 channel (405 nm laser, 610/20 nm bandpass filter, 600 nm longpass filter).

### Mitochondrial hydrogen peroxide detection

MitoPY1 was added at the final concentration of 5 µM to adherent cells in complete culture medium for 30 min at 37°C, protected from light. For positive control, cells were treated with 10 mM H₂O₂ for 1 h at 37°C prior to MitoPY1 staining. Following incubation, cells were washed with ice-cold PBS, trypsinized, and resuspended in 100 µL of PBS. MitoPY1 fluorescence was detected with the FITC channel (488 nm laser, 530/30 nm bandpass filter, 505 nm longpass filter).

### Intracellular ROS detection

Adherent cells were incubated with CellROX Green added directly to the culture medium at the final concentration of 5 µM for 30 min at 37°C, protected from light. For positive control, cells were treated with 10 mM H₂O₂ for 1 h at 37°C prior to staining. Following incubation, cells were washed with ice-cold PBS, trypsinized, and resuspended in PBS. CellROX Green fluorescence was detected with the FITC channel (488 nm laser, 530/30 nm bandpass filter, 505 nm longpass filter).

### Cell cycle analysis by BrdU/PI staining

Cells were seeded at 1.5 x 10^5^ cells/well in 60 mm dishes. On the next day, to induce cell synchronization by starvation, cells were washed once with warm PBS, and medium without FBS was added. After 24 h, the medium was replaced with complete growth medium to release the cells from arrest, and cells were collected at 0, 6, 12 and 24 h after release. Asynchronous cells were collected from parallel dishes that were not subjected to starvation. Cell cycle progression was assessed using 5-bromo-2′-deoxyuridine (BrdU) incorporation and propidium iodide (PI) staining, followed by flow cytometric analysis. At individual time points, cells were incubated with 10 μM BrdU for 30 min at 37 °C to allow for its incorporation into newly synthesized DNA. Cells were then washed with PBS, trypsinized, and 5 x 10^5^ cells per condition were collected by centrifugation at 300 x g for 5 min. The pellets were resuspended in 100 μL of ice-cold PBS and fixed by adding the suspension dropwise to 5 mL ice-cold 70% ethanol while gently vortexing. Samples were then kept at 4°C overnight on a roller. After fixation, cells were centrifuged at 700 x g for 5 min, washed once with PBS, and resuspended in 1 mL of 2 N HCl/0.1% Triton X-100 for 30 min at RT to denature DNA. The samples were then centrifuged at 700 x g for 5 min and neutralized (5 min) with 0.1 M sodium borate buffer. After washing with 1% BSA in PBS, cells were incubated with anti-BrdU-FITC antibody diluted in the staining solution (1:4; 0.5% Tween-20, 1% BSA, and RNase) overnight at 4 °C. Before analysis with the BD LSRFortessa^TM^ SORP, cells were centrifuged at 700 x g for 5 min and resuspended in 200 µL of PBS containing 50 µg/mL PI. BrdU was detected with the FITC channel (488 nm laser, 530/30 nm bandpass filter, 505 nm longpass filter), and PI with the PE-Texas Red channel (561 nm laser, 610/20 nm bandpass filter, 600 nm longpass filter).

Data analysis was done using FlowJo software (v10). Debris and doublets were excluded using FSC/SSC and FSC-A/FSC-H gating, and cell cycle phases were gated on BrdU-FITC versus PI plots. BrdU-positive cells were defined as S phase, while BrdU-negative cells were assigned to G0/G1 (2N DNA content) or G2/M (4N DNA content). The percentage of cells in each phase was calculated relative to the total number of cells gated into the G0/G1, S and G2/M phases, from 3-6 independent experiments.

### Western blot

Cells were seeded in 100 mm dishes at 10^6^ cells per dish, washed with ice-cold PBS after 24 h and harvested by scraping. After centrifugation at 300 x g for 5 min at 4°C, the pellets were resuspended in the RIPA buffer (20 mM Tris-HCl (pH 7.4), 150 mM NaCl, 1 mM EDTA, 1 mM EGTA, 1% NP-40, 0.1% SDS, and 0.5% sodium deoxycholate) supplemented with protease (1:100) and phosphatase (1:10) inhibitor cocktails. The lysate was clarified by centrifugation at 16,000 x g for 20 min, and protein concentration was determined using the BCA Protein Assay Kit.

Samples were then denatured with the sample loading buffer containing DTT at 95°C for 5 min. Equal amounts of protein (20-40 μg) were separated by sodium dodecyl sulfate-polyacrylamide electrophoresis (SDS-PAGE) at 120 V for 90 min. Proteins were transferred to a nitrocellulose membrane at 100 V for 90-120 min. Membranes were stained with Ponceau S solution to verify proper protein transfer, followed by destaining with Tris-buffered saline with 0.1% Tween 20 (TBS-T).

Membranes were then blocked with 5% non-fat dry milk or 5% BSA in TBS-T for 1 h at RT and incubated overnight at 4°C with appropriate primary antibodies (1:1,000, **Supplementary Table S2**), diluted in the blocking solution, under continuous agitation. The following day, membranes were washed thrice with TBS-T and incubated with the corresponding horseradish peroxidase (HRP)-conjugated secondary antibody (1:10,000, **Supplementary Table S2**) for 1 h at RT. Membranes were then washed thrice with TBS-T and incubated with Radiance ECL or Radiance Plus substrates.

Images were acquired using the Azure c600 imaging system (Azure Biosystems, RRID:SCR_027952). The signal from 3-6 biological replicates was quantified by densitometry using Image Studio software (v6.0, LI-COR Biosciences; RRID: SCR_015795). Band intensities were corrected for background using local median background subtraction and normalized to β-actin.

### Cycloheximide chase assay

To assess c-MYC protein stability, cells were seeded in 60 mm dishes at 3 x 10^5^ cells/dish and grown for 24 hours to approximately 70-80% confluency. Protein synthesis was blocked by adding 100 μg/mL cycloheximide (CHX), and cells were harvested at 0, 15, 30, and 60 min after treatment. Protein extraction and western blotting were performed as described above. c-MYC levels were normalized to β-actin and expressed relative to time 0 of each cell line.

#### qPCR

Cells were seeded in 100 mm dishes at 10^6^ cells/dish 24 h before RNA isolation.

RNAzol was used to lyse the cells by adding 1 mL of the reagent directly to the dishes. After careful homogenization by pipetting the lysate several times through a tip, the samples were transferred to Eppendorf tubes, and 400 μL of water was added to the lysates. After vortexing and letting the samples rest for 10 min, DNA and proteins were precipitated by centrifugation at 12,500 x g for 15 min at RT. 4-bromoanisole (BAN) was added to the supernatants for additional purification, and samples were centrifuged once more. RNA was precipitated by incubating the supernatant with ice-cold isopropanol overnight (1:1), pelleted by centrifugation at 14,000 x g for 15 min at 4°C, and washed with ethanol. RNA was allowed to dry and was resuspended in RNase-free water, and its purity and concentration were assessed using NanoDrop (Thermo Fisher, RRID:SCR_018042). 1 μg of RNA was transcribed to cDNA using RevertAid RT Reverse Transcription Kit with random hexamer primers. To assess the expression of target genes (**Supplementary Table S3**), 250 ng of cDNA was used for each qRT-PCR reaction containing HOT FIREPol EvaGreen qPCR Supermix. qRT-PCR was performed using the CFX384 Touch Real-Time PCR Detection System (BioRad, RRID:SCR_018057) with the following settings: initial denaturation (95°C for 12 min) followed by 38 cycles of denaturation, annealing, and extension (95°C for 15 s, 60°C for 20 s, and 72°C for 20 s, respectively). Target genes were normalized to the average of the housekeeping genes *Rplp0* and *Actb*, and changes in gene expression were determined using the ΔΔCt method.

### Proteomics analysis

Samples were diluted with 50 mM ammonium bicarbonate and cleaned using SP3 beads (SpeedBead Magnetic Carboxylate, Cytiva). All chemicals used were purchased from Merck unless stated otherwise. Dithiothreitol and iodoacetamide were used for disulfide bond reduction and alkylation, respectively. Samples were digested by LysC for 2 h, followed by trypsin digestion O/N at 37°C and analyzed using a liquid chromatography system Vanquish (Thermo Fisher) connected to the timsToF SCP mass spectrometer equipped with Captive spray (Bruker Daltonics, RRID:SCR_026542). The mass spectrometer was operated in data-independent acquisition (DIA) mode. Five hundred nanograms of peptide mixture were injected by autosampler on the C18 trap column (Pepmap Neo C18 5µm, 0.3 x 5 mm). Peptides were eluted from the column and separated on a C18 column (Aurora Ultimate C18 250 x 0.075 mm, 1.7 µm) by a linear 90 min water-acetonitrile gradient from 4% to 35% (v/v) acetonitrile at a flow rate of 350 nL/min. The trap and analytical columns were both heated to 50°C.

Raw data were processed by DIA-NN 2.1.0 software (RRID:SCR_022865) (47). The search parameters were set as follows: enzyme – trypsin/P, carbamidomethylation as a fixed modification, oxidation of methionine and acetylation of protein N-terminus as variable modifications. Missed cleavage was set at 2, and match between runs (MBR) was active. The data were searched using the *Mus musculus* protein database.

Differential protein abundance was assessed with the limma package (v.3.64.3) in R (v.4.5.0), using [log2-transformed, normalized] protein intensities. A linear model without intercept was fitted with one coefficient per cell line, and each Miro1ᴷᴼ clone was compared with WT B16 cells, followed by empirical Bayes moderation. For gene set enrichment analysis (GSEA), proteins were ranked by the moderated t-statistic of each contrast, retaining for each gene symbol the protein with the largest absolute value. A combined Miro1ᴷᴼ ranking was obtained by averaging the t-statistics of the three clones. GSEA was then performed with clusterProfiler (v.4.16.0, fgsea algorithm) against the MSigDB Hallmark gene sets for *Mus musculus*, retrieved with msigdbr (v.26.1.1). Gene sets containing 15-500 detected proteins were tested, and those with a Benjamini-Hochberg-adjusted p-value below 0.05 were considered significantly enriched. For the heatmaps, proteins were drawn from the Hallmark sets MYC targets V1 and V2 (MYC), mTORC1 signaling and PI3K-AKT-mTOR signaling (mTOR), and G2M checkpoint, E2F targets, and mitotic spindle (cell cycle). Proteins with a nominal p-value below 0.05 in at least one Miro1ᴷᴼ clone versus WT B16 cells were displayed (one protein per gene, up to 50 per pathway). For each protein, replicate intensities were averaged per cell line and converted to z-scores across cell lines. Proteins were then ordered by hierarchical clustering (Euclidean distance, complete linkage) with the ComplexHeatmap package (v.2.24.1).

### Statistical analysis

All statistical analyses and graphing were performed using GraphPad Prism 8.4.2 software, unless stated otherwise. For bar and line graphs, data are expressed as mean ± SEM calculated from independent biological replicates or individual mice. For violin plots, the full distribution of the analyzed data is displayed (individual cells, FAs, fibers, mitochondria or spheroids, as specified in the figure legends), with the central line representing the median, and the dashed lines indicating the interquartile range (25th–75th percentiles). Data were checked for normal distribution using the Shapiro-Wilk test. Unpaired t-test was used for statistical analysis of two means. In cases where normality was not verified, the Mann-Whitney test was performed. For comparisons involving more than two groups, one-way ANOVA followed by Dunnett’s or Tukey’s multiple-comparison tests was performed. When normality was not verified for multi-group comparisons, the Kruskal-Wallis test followed by Dunn’s multiple-comparison test was used. Two-way ANOVA with Dunnett’s multiple-comparison test was performed for experiments involving two independent variables. P-values are annotated as follows: * -p < 0.05, ∗∗ -p < 0.01, ∗∗∗ -p < 0.001, ∗∗∗∗ -p < 0.0001. Additional details can be found in the respective figure legends and in the relevant methodological section.

## Data availability

The datasets generated/analyzed during this study are available from the corresponding authors upon reasonable request.

The mass spectrometry proteomics data have been deposited to the ProteomeXchange Consortium via the PRIDE partner repository with the dataset identifier PXD087974 and 10.6019/PXD087974 (48) (*Reviewer access details: Project accession: PXD087974, Token: W8H8VNcGEuqb*)

## Code availability

The custom analysis code used in this study is openly available at: https://github.com/IMCF-Biocev/percevalHR-image-analysis-code.

## AUTHORS’ CONTRIBUTION

**G. L. Oliveira:** Conceptualization, investigation, methodology, software, formal analysis, data curation, validation, visualization, funding acquisition, writing–original draft, writing–review and editing. **J. Novak**: Investigation, methodology, software, formal analysis, data curation, validation, visualization. **J. Smigova**: Investigation, formal analysis. **L. Volpini**: Formal analysis, software, data curation, visualization. **P. Botsios**: Investigation. **A. Radikovská**: Investigation. **A. Barzegar-Yarmohammadi**: Investigation. **M. Hrysiuk**: Investigation. **P. Brisudova**: Investigation. **M. Kratky**: Investigation. **O. Tolde**: Investigation. **Z. Cockova**: Software. **B.B. Endaya**: Investigation. **I. Tohtova**: Investigation. **J. Prochazka**: Investigation. **M.V. Berridge**: Writing–review and editing. **J. Brabek**: Supervision, funding acquisition, resources. **P.J. Oliveira**: Supervision, writing–review and editing. **Z. Nahacka**: Conceptualization, investigation, methodology, formal analysis, data curation, validation, visualization, supervision, writing–original draft, writing–review and editing. **J. Neuzil**: Conceptualization, supervision, funding acquisition, resources, writing–original draft, writing–review and editing.

## ACKNOWLEDGEMENTS

This work was supported by BIOCEV European Regional Development Fund CZ.1.05/1.100/02.0109 and Institute of Biotechnology RVO 86652036; Praemium Academiae by the Czech Academy of Sciences to Ji.N.; by FCT PhD scholarship 2020.04765.BD and by the project MEYS CZ LM2023050 Czech-BioImaging to G.L.O.; by Grant Agency of Charles University GA UK 320922 to Ja.N.; GA UK 522526 to A.R.; GA UK 111624 to M.H.; GA UK 408222 to Pe.B.; GA UK 160426 to M.K; by the Ministry of Health of the Czech Republic in cooperation with the Czech Health Research Council under project No. NW26A-NUVR to J.Š., O.T. and J.B. The NW26A-NUVR project is implemented in collaboration with the National Institute for Cancer Research (NICR).

The authors used services of the Czech Centre for Phenogenomics (CCP) at the Institute of Molecular Genetics supported by the Czech Academy of Sciences RVO 68378050 and by MEYS CZ LM2023036; Imaging Methods Core Facility at BIOCEV-a member of Euro-BioImaging ERIC and Czech-BioImaging national infrastructure supported by MEYS CZ LM2023050; and Structural Mass Spectrometry core facility of CIISB, Instruct-CZ Centre, supported by MEYS CZ LM2023042 and European Regional Development Fund-Project “Innovation of Czech Infrastructure for Integrative Structural Biology” (No. CZ.02.01.01/00/23_015/0008175). Fig. 1A, 2A, and Suppl. Fig. 1H were created with BioRender.

## Notes

### Competing Interest Statement

The authors have declared no competing interest.

