## Supplementary data for "Miro1 Links Mitochondrial Distribution to mTORC1-MYC Signaling to Regulate Melanoma Metastasis"

#### SUPPLEMENTARY TABLES

**Supplementary Table 1**. Reagent and material list.

| Reagent or material | Manufacturer | Cat. No. |
| --- | --- | --- |
| 2-deoxy-D-Glucose (2-DG) | Merck | D6134 |
| 4-bromoanisole (BAN) | Molecular Research Center | NC9734505 |
| 5-bromo-2′-deoxyuridine (BrdU) | Merck | B5002 |
| Antimycin A | Merck | A8674 |
| Bovine serum albumin (BSA) | Merck | A7030 |
| C18 column | Ionopticks | AUR4-25075C18 |
| C18 trap column | Thermo Fisher Scientific | 03-255-018 |
| Calcium chloride | Merck | C5670 |
| Carbonyl cyanide m-chlorophenyl hydrazone (CCCP) | Merck | C2759 |
| CellMask™ Orange Plasma Membrane Stain | Thermo Fisher Scientific | C10045 |
| CellROX Green | Thermo Fisher Scientific | C10492 |
| CellTiter-Glo Luminescent Cell Viability Assay | Promega | G7570 |
| Chloroquine diphosphate salt | Merck | C6628 |
| Crystal violet | Merck | C3886 |
| Cycloheximide (CHX) | Merck | C1988 |
| D-(+)-Glucose | Merck | G7021 |
| D-(+)-Galactose | Merck | G5388 |
| Dulbecco's Modified Eagle Medium (DMEM) | Merck | D5030 |
| DMEM (high glucose) | Merck | D6429 |
| Dithiothreitol (DTT) | Promega | P117A |
| *E. coli strain Stbl3* | Thermo Fisher Scientific | C737303 |

| | | |
| --- | --- | --- |
| Eosin Y solution | Roth | X883.2 |
| Ethylenediaminetetraacetic acid (EDTA) | Merck | 03690 |
| Ethylene glycol-bis(2-aminoethylether)-N,N,N′,N′-tetraacetic acid (EGTA) | Merck | E3889 |
| Fetal bovine serum (FBS) | Merck | F7524 |
| Fibronectin | Thermo Fisher Scientific | 33010018 |
| Glycine | Serva | 23390 |
| Harris Hematoxylin Solution, Modified | Merck | HHS32-1L |
| HEPES | Amresco | 0511 |
| Hoechst 33258 | Thermo Fisher Scientific | H3569 |
| Hoechst 33342 | Merck | B2261 |
| HOT FIREPol EvaGreen qPCR Supermix | Solis Biodyne | 08-36-00020 |
| Hydrochloric acid (HCl) | Merck | 84415 |
| ibidi Culture-Insert 2-Well | Ibidi GmbH | 80209 |
| Incucyte 96-well wound-maker tool | Sartorius | 4563 |
| Incucyte ImageLock 96-well plate | Sartorius | BA-04857 |
| Incucyte Scratch Wound Analysis Software Module | Sartorius | 9600-0012 |
| LysC | Promega | VA1170 |
| MicroTissues® 3D Petri Dish® micromolds (size L, 9 x 9) | Merck | Z764019 |
| MitoPY1 | Tocris Bioscience | 4428 |
| MitoSOX | Thermo Fisher Scientific | M36008 |
| MitoTracker™ Deep Red | Thermo Fisher Scientific | M22426 |
| MycoAlert Mycoplasma detection kit | Lonza | LT07-318 |
| N,N-Bis(2-hydroxyethyl)-2-aminoethanesulfonic acid (BES) | Merck | B6137 |
| Nitrocellulose membrane (0.45 µm) | Bio-Rad | 1620115 |
| Non-fat dry milk | Serva | 42590.01 |
| NP-40 | Fluka | 74385 |

| | | |
|---|---|---|
| NucleoBond Xtra Midi kit | Macherey-Nagel | 740410 |
| Oligomycin | Merck | O4876 |
| Paraformaldehyde (4%) | Merck | P6148 |
| PEG-it Virus Precipitation Solution | System Biosciences | LV810A-1 |
| Pierce BCA Protein Assay Kit | Thermo Fisher Scientific | 23225 |
| Pierce Phosphatase Inhibitor Mini Tablets | Thermo Fisher Scientific | A32957 |
| Poly-L-lysine | Merck | P4707 |
| Ponceau S | Serva | 33429 |
| Propidium iodide (PI) | Merck | P4864 |
| Protease inhibitor cocktail | Merck | P2714 |
| QCM™ Gelatin Invadopodia Assay (Red) | Merck | ECM671 |
| Radiance ECL substrate | Azure Biosystems | AC2204 |
| Radiance Plus substrate | Azure Biosystems | AC2103 |
| RevertAid RT Reverse Transcription Kit | Thermo Fisher Scientific | K1691 |
| RNAse A | Merck | R6513 |
| RNAzol | Molecular Research Center | RN190 |
| Rotenone | Merck | R8875 |
| Saponin | Merck | 47036 |
| SiR-actin kit | Spirochrome | SC001 |
| Sodium borate | Fluka | 71999 |
| Sodium chloride | Merck | S3014 |
| Sodium deoxycholate | Merck | D5670 |
| Sodium dodecyl sulfate (SDS) | Merck | L3771 |
| Sodium hydroxide (NaOH) | Merck | S5881 |
| Sodium phosphate dibasic | Merck | S7907 |
| Sodium pyruvate | Merck | P5280 |

| | | |
|---|---|---|
| Tetramethylrhodamine Methyl Ester (TMRM) | Merck | T5428 |
| Transdux Max | System Biosciences | LV860A-1 |
| Tris | Serva | 37181 |
| Triton X-100 | Merck | T8787 |
| Trypsin Gold, Mass Spectrometry Grade | Promega | V5280 |
| Tween 20 | Merck | P7949 |
| Vectashield Vibrance antifade mounting medium | Vector Laboratories | H-1700 |
| XFe96 Seahorse FluxPaks | Agilent | 103775-100 |

**Supplementary Table 2.** Antibody list

| Antibody | Application | Manufacturer | Cat. No. | RRID |
| --- | --- | --- | --- | --- |
| β-Actin | WB | Cell Signaling | 3700 | AB_2242334 |
| Aldolase | WB | Novus Biologicals | NBP2-42620 | AB_3306474 |
| AMPKα | WB | Cell Signaling | 2532 | AB_330331 |
| BrdU-FITC | FC | BD Biosciences | 347583 | AB_400327 |
| c-MYC | WB | Cell Signaling | 9402 | AB_2151827 |
| Cyclin A | WB | Rockland | 200-301-P30 | AB_2611360 |
| Cyclin D1 | WB | Cell Signaling | 55506 | AB_2827374 |
| Cyclin E1 | WB | Cell Signaling | 20808 | AB_2783554 |
| GLUT1 | WB | Abcam | ab15309 | AB_301844 |
| HKII | WB, ICC | Abcam | ab209847 | AB_2904621 |
| LDHA | WB | Cell Signaling | 2012 | AB_2137173 |
| p21 | WB | Abcam | ab109199 | AB_10861551 |
| p53 | WB | Cell Signaling | 9282 | AB_331476 |
| PFKFB3 | WB | Cell Signaling | 13123 | AB_2617178 |
| phospho-AMPK (Thr172) | WB | Cell Signaling | 2535S | AB_331250 |
| phospho-p53 (Ser15) | WB | Cell Signaling | 9286 | AB_331741 |
| phospho-S6k (Thr389) | WB | Cell Signaling | 9205S | AB_330944 |
| phospho-paxillin (Tyr118) | ICC | Invitrogen | 44-722G | AB_2533733 |
| phospho-Raptor (Ser792) | WB | Cell Signaling | 2083S | AB_2249475 |
| PKM2 | WB | Cell Signaling | 4053 | AB_1904096 |
| Raptor | WB | Cell Signaling | 2280S | AB_561245 |
| RHOT1 (Miro1) | WB | Atlas Antibodies | AMAb90852 | AB_2665691 |
| S6k | WB | Santa Cruz | sc-8418 | AB_628094 |
| Sestrin2 | WB | Abcam | ab178518 | AB_2716805 |

| | | | | |
|---|---|---|---|---|
| TOM20 | ICC | Abcam | ab186735 | AB_2889972 |
| Vinculin | ICC | Sigma | V9131 | AB_477629 |
| Anti-Mouse IgG (H+L)-HRP Conjugate | WB | Bio-Rad | 1706516 | AB_2921252 |
| Anti-Rabbit IgG (H+L)-HRP Conjugate | WB | Bio-Rad | 1706515 | AB_11125142 |
| Alexa Fluor 488, anti-Mouse IgG (H+L) | ICC | Thermo Fisher Scientific | A-11001 | AB_2534069 |
| Alexa Fluor 488, anti-Rabbit IgG (H+L) | ICC | Thermo Fisher Scientific | A-11008 | AB_143165 |
| Alexa Fluor 594, anti-Mouse IgG (H+L) | ICC | Thermo Fisher Scientific | A-11032 | AB_2534091 |

WB: western blot; ICC: immunocytochemistry; FC: flow cytometry

**Supplementary Table 3 —** Primer sequences

| Gene | Forward sequence | Reverse sequence |
| --- | --- | --- |
| *Actb* | CATTGCTGACAGGATGCAGAAGG | TGCTGGAAGGTGGACAGTGAGG |
| *Cad* | TACGCAGTTCTCATCGACCA | TGGGAGTTGCATGAAGAGTG |
| *Cdk2* | TCATGGATGCCTCTGCTCTCAC | TGAAGGACACGGTGAGAATGGC |
| *Cdkn1a* (p21) | TCGCTGTCTTGCACTCTGGTGT | CCAATCTGCGCTTGGAGTGATAG |
| *cMyc* | TCGCTGCTGTCCTCCGAGTCC | GGTTTGCCTCTTCTCCACAGAC |
| *Cyclin D1* | GCGTACCCTGACACCAATCTC | CTCCTCTTCGCACTTCTGCTC |
| *Cyclin E1* | GTGGCTCCGACCTTTCAGTC | CACAGTCTTGTCAATCTTGGCA |
| *Eif3d* | CGCTACTTGGAAGTGTCAGAGC | GACGGTGTGAAAGATGCGCTTG |
| *Enolase 1* | TACCGCCACATTGCTGACTTGG | GCTTGTTGCCAGCATGAGAACC |
| *HK2* | GTGTGCTCCGAGTAAGGGTG | CAGGCATTCGGCAATGTGG |
| *Impdh2* | CTTGCTGGTGTGGATGTAGTGG | GCCTCCAATGACCTGTAGACTG |
| *Kpna2* | CAAACACGGTGCGATTGACCCA | GAAGAATCTGCTCAACGGCGTC |
| *Ldha* | ACGCAGACAAGGAGCAGTGGAA | ATGCTCTCAGCCAAGTCTGCCA |
| *Mcm5* | GGAGGCATTGAGACTGTTCCAG | AGACACCTGAGAGCCAATGGCA |
| *Npm1* | GCACATTAGTGGACAGCATCTAG | GTTACCACCTCCAGGAGCAGAT |
| *Rcl1* | TCGTGGATTCCGCAAGGAGCAT | GTAGTCTCTGCAACCAGCGACA |
| *Rplp0* | AGATTCGGGATATGCTGTTGGC | TCGGGTCCTAGACCAGTGTTC |
| *Tcof1* | GAGGACTCAGACAGCAGTAGTG | GTGTTCACAGCCTGGACTCCTT |
| *Tert* | GAAAGTAGAGGATTGCCACTGGC | CGTATGTGTCCATCAGCCAGAAC |

### SUPPLEMENTARY FIGURES

#### Supplementary Figure S1

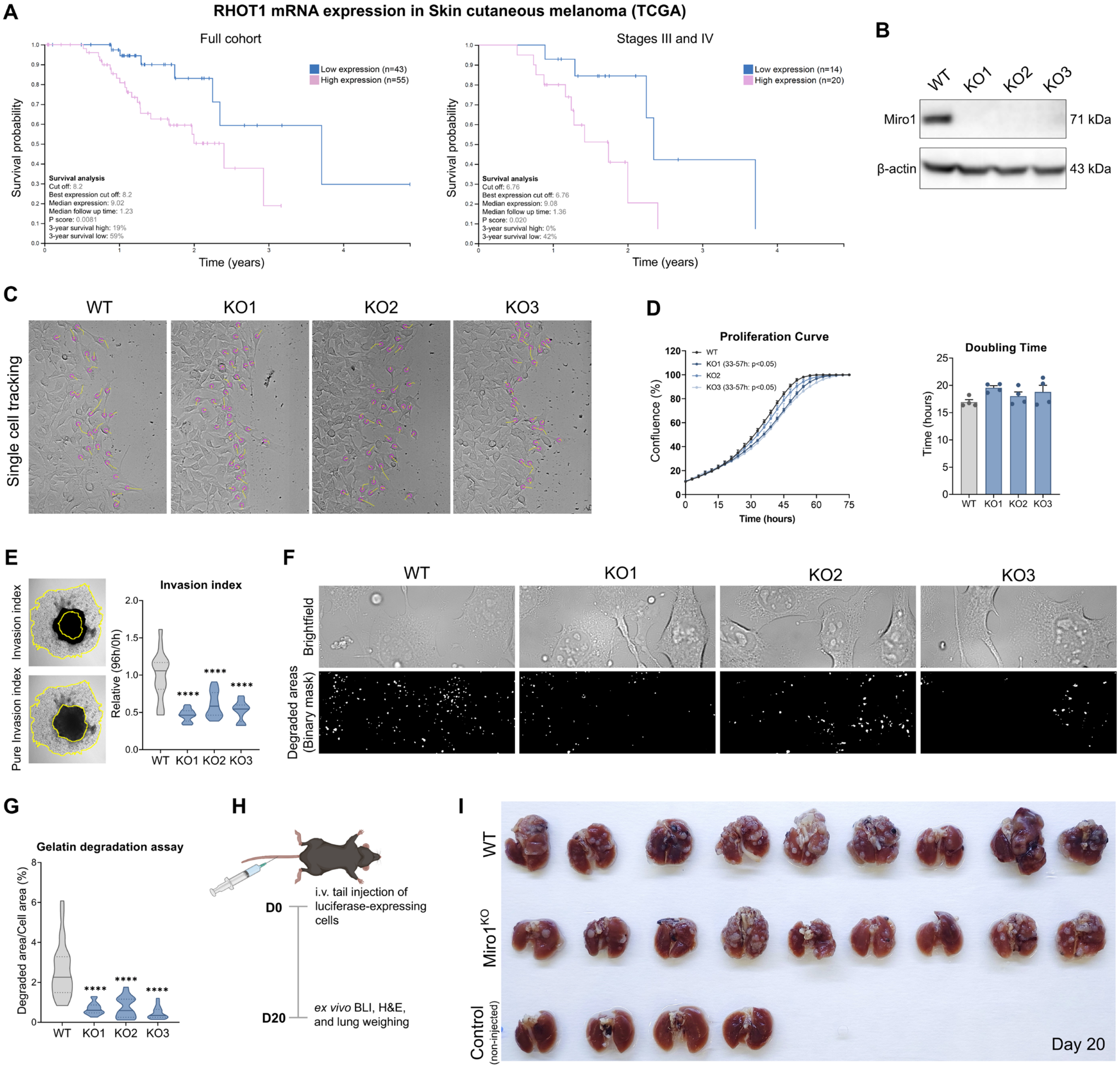



**Supplementary Figure S1. Characterization of WT and $Miro1^{KO}$ B16 cells, and of their migration, invasion, and lung colonization.** **A,** Kaplan-Meier overall survival of patients with skin cutaneous melanoma (TCGA) with low or high *RHOT1* mRNA expression, in the full cohort (n=98) and in stage III and IV patients (n=34). Image credit: Human Protein Atlas (proteinatlas.org); data available from v25.proteinatlas.org/ENSG00000126858-RHOT1/cancer/melanoma. **B,** Western blot confirming the depletion of Miro1 in the three KO cell lines. **C,** Representative images of WT and $Miro1^{KO}$ cells with the tracks of individual cells over 90 min. **D,** Proliferation curves, assessed as confluence over time, and the respective doubling time (n=4). Differences between WT and KO1 or KO3 cells were significant between 33 and 57 h ($p<0.05$). **E,** Representative images of collagen-embedded spheroids, showing the total and the pure invasion areas, and quantification of the invasion index (outgrowth area at 96 h relative to 0 h). **F,** Gelatin degradation assay, with representative brightfield, degraded area, and binary mask images, and **G**, quantification of the degraded area relative to the cell area (n=3). **H,** Experimental metastasis model, in which luciferase-expressing cells were injected intravenously into male C57BL/6J mice (12–15 weeks). **I,** Lungs of mice injected with WT or $Miro1^{KO}$ cells, and of non-injected controls, at day 20. Data are presented as mean ± SEM (D) or as violin plots showing the median and quartiles (E, G). Statistical analysis was performed using one-way ANOVA with Dunnett’s test, or the Kruskal-Wallis test with Dunn’s test, as appropriate. *$p < 0.05$, **$p < 0.01$, ****$p < 0.0001$.

### Supplementary Figure S2

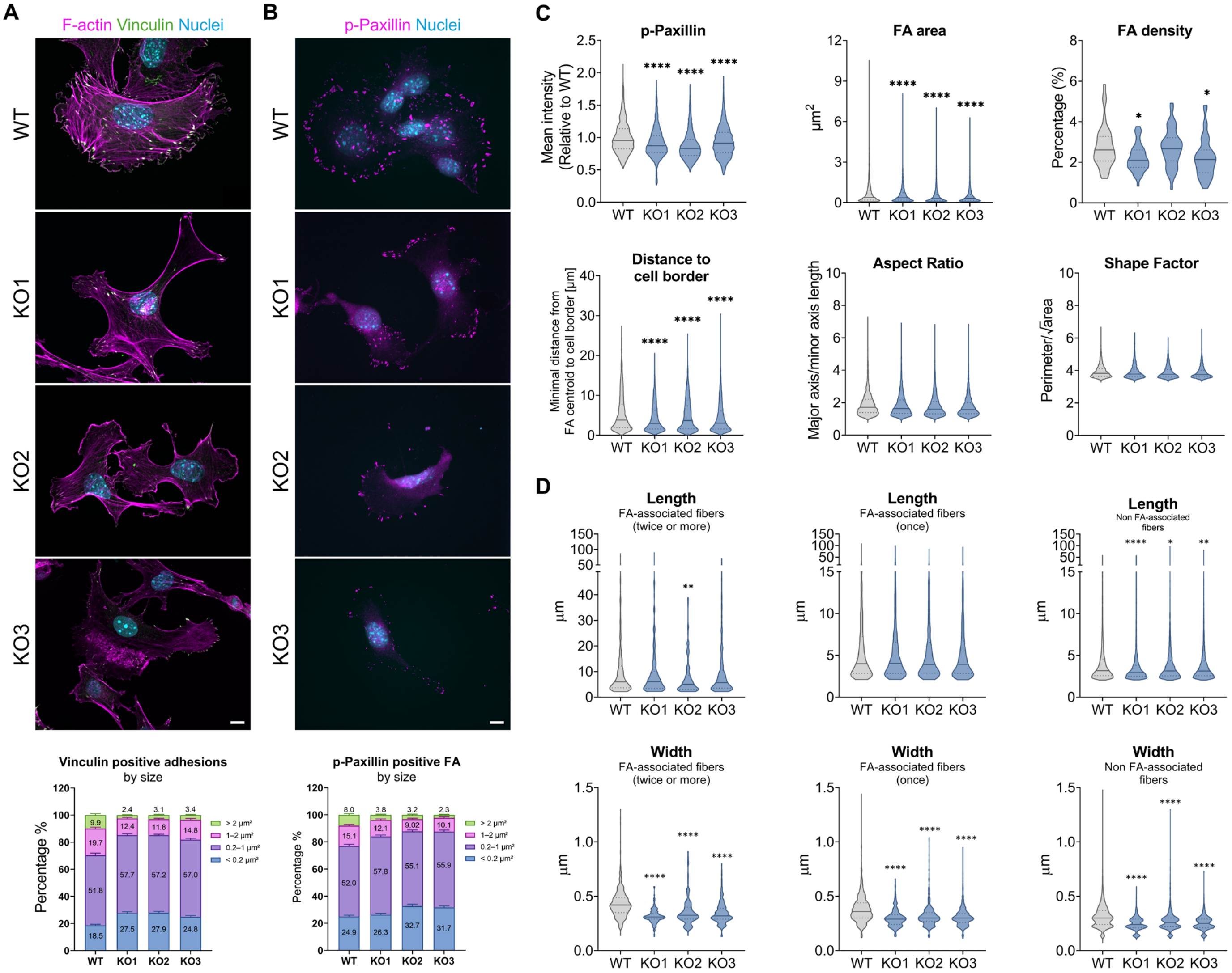


**Supplementary Figure S2. Focal adhesion and actin fiber features of WT and $Miro1^{KO}$ B16 cells. A,** Representative overlay images of vinculin (green), F-actin (magenta), and nuclei (cyan), and the respective quantification of the distribution of vinculin-positive focal adhesions (FAs) by size, expressed as the percentage (45-80 cells/condition, from n=4). Scale bar = 10 µm. **B,** Representative images of WT and $Miro1^{KO}$ cells stained for phosphorylated paxillin (p-paxillin, Tyr118, magenta) and nuclei (cyan), and the respective quantification of the distribution of p-paxillin-positive FAs by size, expressed as the percentage. Scale bar = 10 µm. **C,** Quantification of p-paxillin intensity per FA (relative to WT), FA area, FA density (percentage of the cell area occupied by FAs), minimal distance from the FA centroid to the cell border, FA aspect ratio and shape factor, and distribution of p-paxillin-positive FAs by size (15-30 cells/condition, from n=2). **D,** Length and width of actin fibers contacting two or more FAs, one FA, or no FAs (15-30 cells/condition, from n=4). Data are presented as mean ± SEM (A, C) or as violin plots showing the median and the interquartile range (C, D). Statistical analysis was performed using one-way ANOVA with Dunnett’s test or the Kruskal-Wallis test with Dunn’s test, as appropriate. $*p < 0.05$, $**p < 0.01$, $****p < 0.0001$.

### Supplementary Figure S3

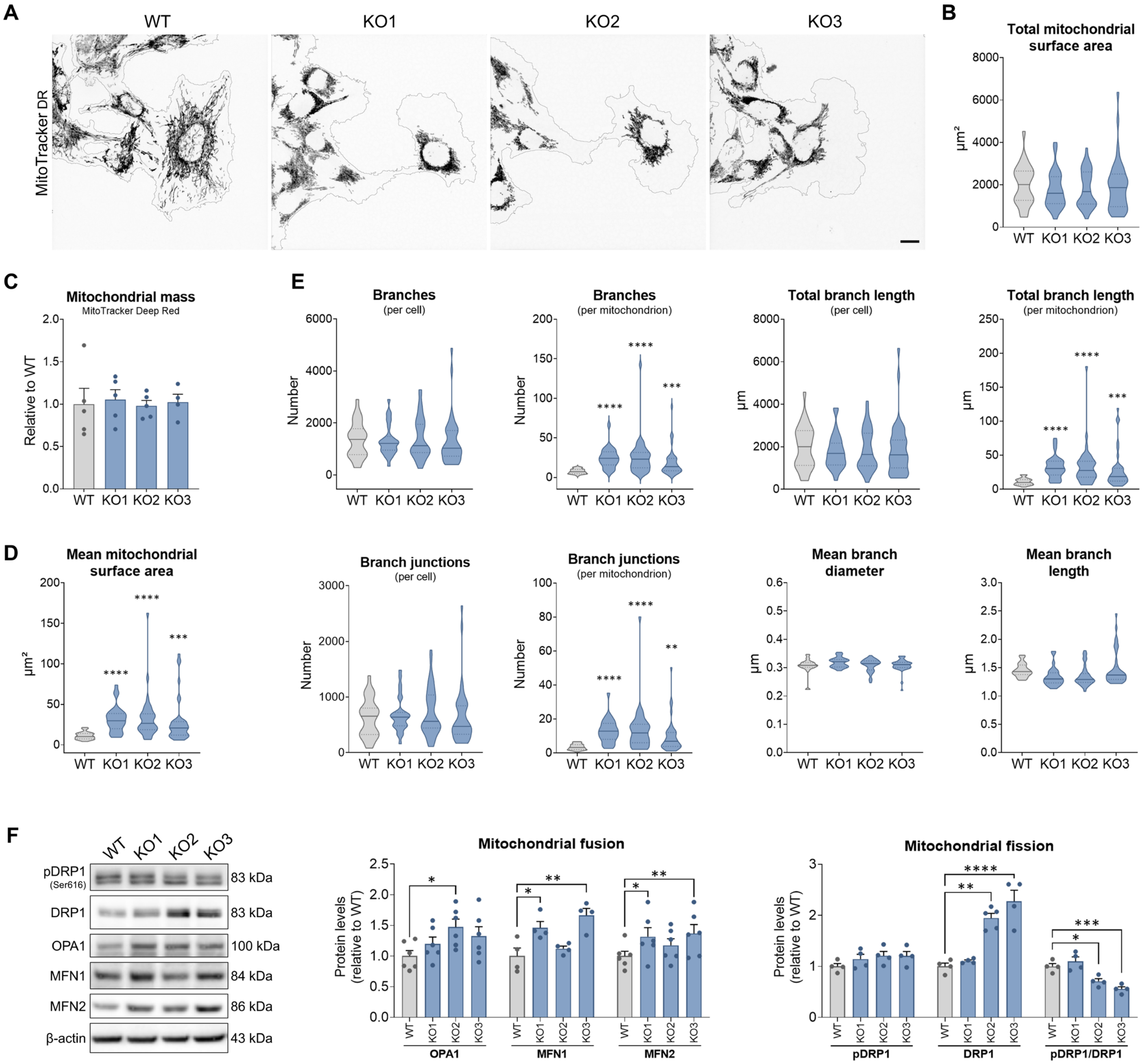



**Supplementary Figure S3. Mitochondrial morphology and fusion and fission proteins in WT and $Miro1^{KO}$ B16 cells. A,** Representative inverted images of mitochondria labeled with MitoTracker Deep Red (DR) in migrating WT and $Miro1^{KO}$ cells. The cell outline (gray line) was defined by CellMask Orange staining. Scale bar = 10 µm. **B,** Total mitochondrial surface area per cell. **C,** Mitochondrial mass assessed by flow cytometry using MitoTracker DR, relative to WT cells. **D,** Mean mitochondrial surface area. **E,** Branching analysis of the mitochondrial network, shown as the number of branches, total branch length and number of branch junctions per cell and per mitochondrion, and as the mean branch diameter and length. **F,** Representative western blot images and quantification of mitochondrial fusion and fission proteins, relative to WT cells and normalized to β-actin. Data are presented as violin plots showing the median and the interquartile range (B, D, E; 28-41 cells/condition, from n=4) or as mean ± SEM (C, F), where each dot represents one independent experiment. Statistical analysis was performed using one-way ANOVA with Dunnett’s test or the Kruskal-Wallis test with Dunn’s test, as appropriate. $*p < 0.05$, $**p < 0.01$, $***p < 0.001$, $****p < 0.0001$.

### Supplementary Figure S4

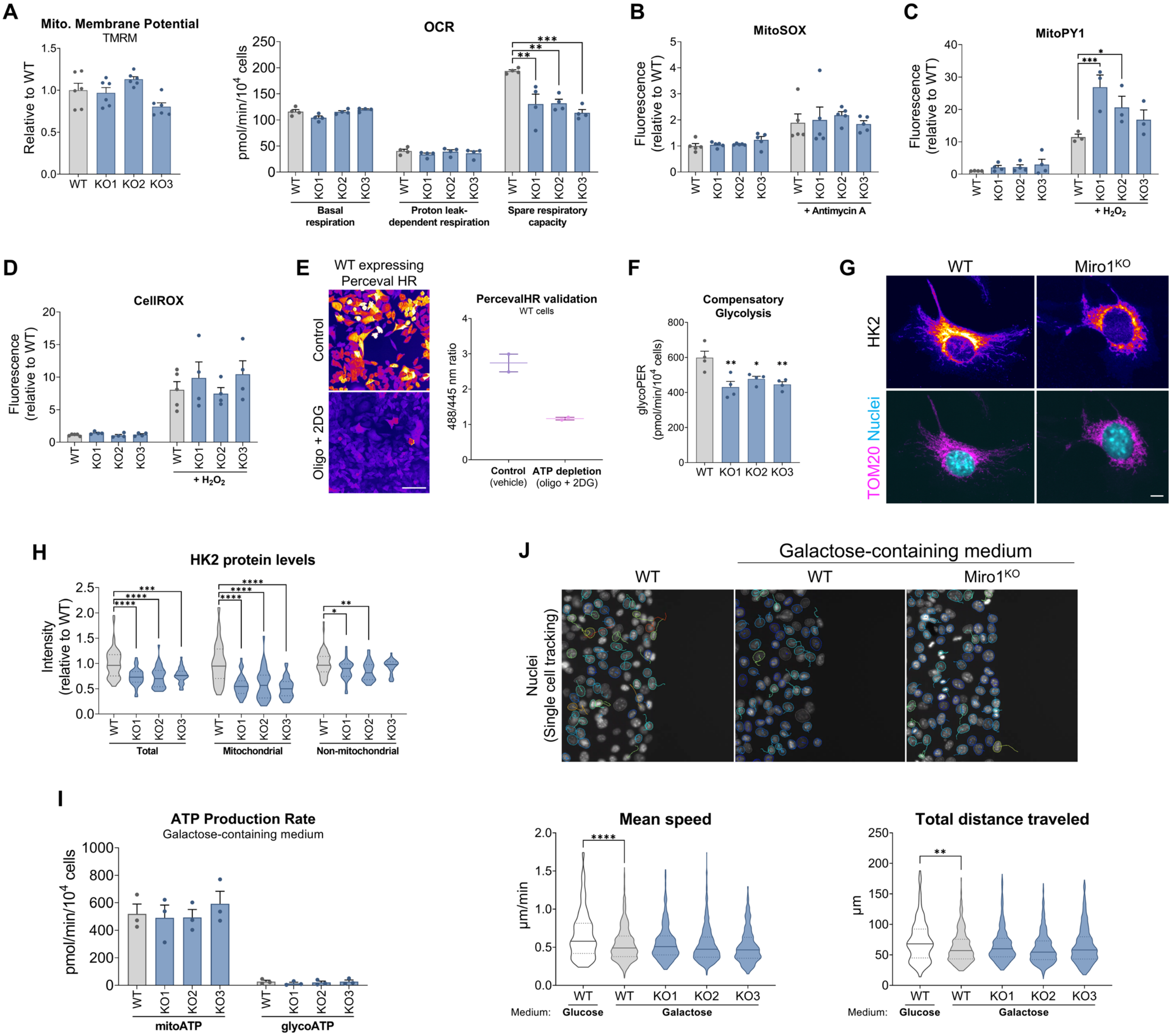


**Supplementary Figure S4. Mitochondrial function, glycolysis, and the effect of galactose on migration in WT and $Miro1^{KO}$ B16 cells. A,** Mitochondrial membrane potential assessed by flow cytometry using TMRM, relative to WT, and basal respiration, proton leak-dependent respiration, and spare respiratory capacity, calculated from the oxygen consumption rate (OCR) of the MitoStress assay. **B-D,** Mitochondrial superoxide (MitoSOX, B), mitochondrial hydrogen peroxide (MitoPY1, C), and total intracellular ROS (CellROX, D) under basal conditions and after treatment with antimycin A (B) or $H_2O_2$ (C, D), shown relative to untreated WT. **E,** PercevalHR validation in B16 WT cells. The ATP:ADP index was measured in control cells (vehicle) and after ATP depletion with oligomycin (oligo) and 2-deoxyglucose (2DG). Each dot represents one independent experiment. Scale bar = 100 µm. **F,** Compensatory glycolysis, calculated from the glycolytic proton efflux rate (glycoPER) from the glycolytic rate assay. **G,** Representative images of HK2 (pseudocolor), mitochondria (magenta), and nuclei (cyan) in WT and $Miro1^{KO}$ cells (scale bar = 10 µm), and **H,** quantification of total, mitochondrial, and non-mitochondrial HK2 intensity, relative to WT. **I,** ATP production rates (mitochondrial [mitoATP] and glycolytic [glycoATP]) in cells cultured in galactose-containing medium. **J,** Representative images of WT and $Miro1^{KO}$ cells with the tracks of individual nuclei after scratch in galactose-containing medium, compared with WT cells in glucose-containing medium, and the respective mean speed and total distance traveled over 120 min. Data are presented as mean ± SEM, where each dot represents one independent experiment (A-F, I), or as violin plots showing the median and the interquartile range (H, J). Statistical analysis was performed using one-way ANOVA with Dunnett’s test or the Kruskal-Wallis test with Dunn’s test, as appropriate. $*p < 0.05$, $**p < 0.01$, $***p < 0.001$, $****p < 0.0001$.

### Supplementary Figure S5

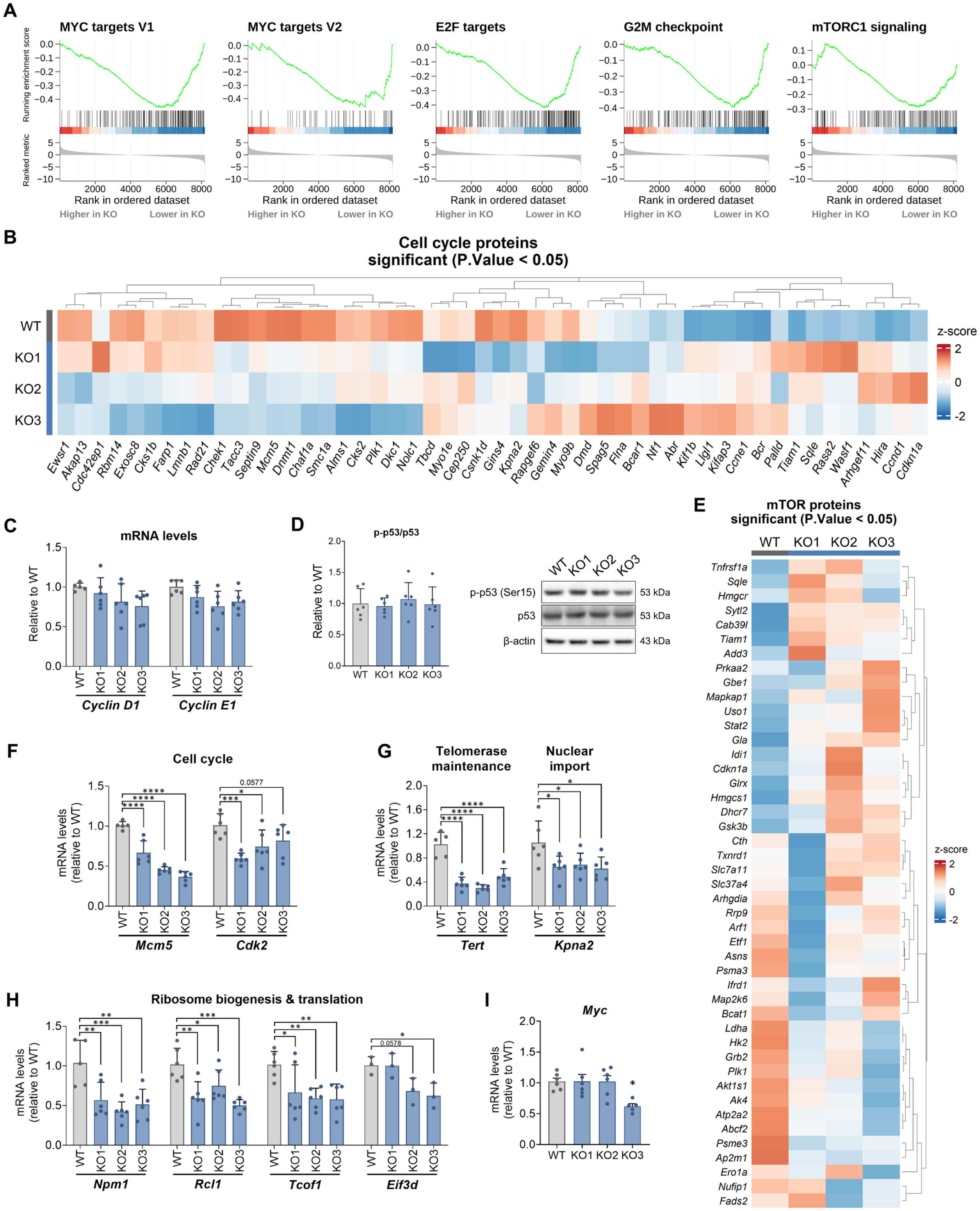

**Supplementary Figure S5. Proteomic signatures and MYC target expression in Miro1$^{KO}$ cells.** **A,** GSEA enrichment plots of the Hallmark gene sets MYC targets V1 and V2, E2F targets, G2M checkpoint and mTORC1 signaling, in Miro1$^{KO}$ versus WT cells. **B,** Heat map of cell cycle proteins differentially abundant (nominal $p<0.05$) in at least one Miro1$^{KO}$ clone compared with WT cells in the proteomic dataset, displayed as z-scores of the group means, with hierarchical clustering of the proteins. **C,** *Cyclin D1* and *Cyclin E1* mRNA levels, relative to WT. **D,** Representative western blot images and quantification of p53 and phosphorylated p53 (Ser15). **E,** Heat map of mTOR pathway proteins differentially abundant (nominal $p<0.05$) in at least one Miro1$^{KO}$ clone compared with WT cells, displayed as in (B). **F-H,** mRNA levels of MYC target genes involved in cell cycle progression (F), telomerase maintenance, nuclear import (G), and ribosome biogenesis and translation (H), relative to WT. **I,** *Myc* mRNA levels, relative to WT cells. Data are presented as mean ± SEM, where each dot represents one independent experiment (n=3-6). Statistical analysis was performed using one-way ANOVA with Dunnett’s test. $*p < 0.05$, $**p < 0.01$, $***p < 0.001$, $****p < 0.0001$.
